# Adipocytes Kindlin-2/TFEB signaling reprograms adipose inflammation to modulate osteoarthritis via the adipo-joint axis

**DOI:** 10.64898/2026.11.27.769806

**Authors:** Guixing Ma, Wei Pang, Fen Wang, Zhen Ding, Rui Du, Yong Chen, Siyuan Cheng, Litong Chen, Huiling Cao

## Abstract

Osteoarthritis (OA) is a chronic and progressive joint disorder that primarily affects the elderly. Although obesity is a major risk factor for OA, the specific contributions of adiposity and adipocyte dysfunction to OA pathogenesis remain poorly defined. Here, we identify a critical regulatory axis involving Kindlin-2 and TFEB that governs inflammation reprogramming in adipose tissue and modulates OA progression. Mechanistically, Kindlin-2 facilitates the interaction between TFEB and 14-3-3 proteins, thereby restricting TFEB nuclear translocation, suppressing autophagic flux, promoting pro-inflammatory signaling, and impairing anti-inflammatory responses. Adipocyte-specific deletion of Kindlin-2 attenuates adipose tissue inflammation and mitigates OA development in both destabilization of the medial meniscus (DMM) and age-related OA models. In contrast, adipocyte-specific TFEB deletion abolishes the protective effects of Kindlin-2 deficiency. Moreover, systemic administration of TFEB activators-including the curcumin analog C1 and the flavonoid naringenin-ameliorates OA pathology primarily through modulation of the Kindlin-2/TFEB axis in adipocytes. Notably, mRNA-based silencing of Kindlin-2 recapitulates these therapeutic benefits. Together, our findings uncover a previously unrecognized role of the Kindlin-2/TFEB pathway in adipocytes as a key driver of OA pathogenesis and highlight this axis as a promising therapeutic target for OA intervention.

## Introduction

Osteoarthritis (OA) is a chronic, degenerative joint disease that is strongly associated with aging^1^ and represents a major cause of disability worldwide, ranking fourth among the leading causes of disability^2^. Clinically, OA is characterized by joint pain, inflammation, and progressive loss of mobility, ultimately impairing physical activity and quality of life. Pathologically, OA arises from an imbalance between cartilage matrix synthesis and degradation, resulting in persistent inflammation and eventual cartilage erosion. Subchondral bone remodeling and osteophyte formation further contribute to disease progression^3^.

Obesity is a well-established risk factor for OA. Approximately two-thirds of OA patients present with obesity, and obese individuals exhibit a substantially elevated risk of developing OA compared to non-obese individuals^4–7^. Traditionally, this link has been attributed to excessive mechanical loading on weight-bearing joints^8^. However, growing evidence suggests that metabolic dysregulation and chronic low-grade inflammation associated with obesity-termed “metaflammation”-also play a central role in OA pathogenesis^9–11^. Obesity-driven inflammation involves widespread alterations in both innate and adaptive immunity, with adipose tissue emerging as a major contributor^12–17^. As the largest endocrine organ, adipose tissue secretes lipid mediators, microRNAs, and hormones that regulate systemic metabolic homeostasis^6,7,18–24^. Under metabolic stress, adipose tissue undergoes inflammation reprogramming, toward a pro-inflammatory state^16,25,26^, characterized by reduced secretion of anti-inflammatory mediators such as Interleukin-10 (IL10) and Interleukin-1 receptor antagonist (IL1ra), and increased release of pro-inflammatory cytokines including Interleukin-1 (IL1), Interleukin-6 (IL6), and Tumor necrosis actor-alpha (TNFα)^27–31^. These mediators recruit and activate immune cells, thereby amplifying local inflammation in a self-perpetuating cycle that may drive irreversible pathological consequences^28^.

The relationship between adipose tissue and OA is thus multifaceted, extending beyond body weight per se^5^. Emerging evidence indicates that adipose tissue actively regulates OA progression through paracrine and systemic mechanisms that influence cartilage degradation, synovial inflammation, and subchondral bone remodeling^28,32,33^. The molecular mechanisms linking adipose tissue dysfunction to OA pathogenesis remain incompletely understood, notably, the intrinsic mechanisms by which adipose tissue contributes to the regulation of OA pathogenesis.

We previously demonstrated that Kindlin-2, a focal adhesion protein, is essential for adipose tissue development, and that its loss impairs adipocyte hypertrophy^34^. Here, we show that adipocyte-specific deletion of Kindlin-2 markedly attenuates both surgically induced and age-related OA progression. Mechanistically, Kindlin-2 deficiency suppresses adipose inflammation by enhancing anti-inflammatory and reducing pro-inflammatory cytokines. Co-culture experiments further demonstrate that loss of adipocyte Kindlin-2 alleviates IL1β-induced joint inflammation through systemic modulation of inflammatory factor levels. These effects are mediated via transcription factor EB (TFEB), a master regulator of autophagy^35–41^. Deletion of Kindlin-2 reduces the interaction between TFEB and 14-3-3, thereby stabilizing TFEB and promoting its nuclear translocation. Conversely, adipocyte-specific deletion of TFEB abolishes the protective effects of Kindlin-2 deficiency. Moreover, systemic administration of TFEB activators-including the curcumin analog C1^42–44^ and naringenin^45^-confers protection against OA, primarily through the adipocyte Kindlin-2/TFEB axis. Notably, therapeutic silencing of Kindlin-2 using mRNA-based approaches recapitulates these protective benefits.

Together, these findings identify adipocyte Kindlin-2 as a key regulator of OA progression and establish the adipocyte Kindlin-2/TFEB axis as a promising therapeutic target for OA intervention.

## Results

### Obesity exacerbates destabilization of the medial meniscus (DMM)-induced osteoarthritis

To delineate the pathogenic contribution of obesity to OA development, we employed a hyperphagia-induced obesity model using leptin-deficient mice (ob/ob mice, refer as ob). Leptin is a pivotal hormone regulating food intake, and its deficiency results in hyperphagia and consequent obesity^46^. Compared with lean wild-type littermates, ob mice exhibited markedly accelerated OA progression 4 weeks after DMM surgery (Fig.S1A). MicroCT analysis revealed pronounced joint surface irregularities, increased osteophyte formation, and subchondral bone sclerosis in obese mice (Fig.S1B-D). Consistently, hematoxylin and eosin (H&E) and safranine O & fast green (S&F) staining demonstrated accelerated degradation of the articular cartilage matrix, which normally functions to protect and cushion joints (Fig.S1E-H). Moreover, Immunohistochemical (IHC) and immunofluorescence (IF) staining showed that obesity was associated with increased expression of cartilage catabolic markers, including Runx2, MMP13 and Col10a1, accompanied by reduced expression of cartilage anabolic markers such as Acan, and Sox9 (Fig.S1I-L).

### Loss of adipocyte Kindlin-2 protects against DMM-induced osteoarthritis in mice

Consistent with our previous findings that aging and high-fat (HFD) feeding increase adipocyte Kindlin-2 expression, Leptin-deficient (ob/ob) mice also exhibited elevated Kindlin-2 levels in adipocytes (Fig.S1M-O). Notably, adipocyte-specific deletion of Kindlin-2 reduced lipohypertrophy^34^, a phenotype known to promote a pro-inflammatory microenvironment^47^. These observations led us to hypothesize that adipocyte Kindlin-2 contributes to OA progression. To test this hypothesis, we generated mice with adipocyte-specific Kindlin-2 deletion, as we previously described^34^. Briefly, *Kindlin-2^fl/fl^* mice were crossed with *Adipoq-Cre* mice to obtain *Adipoq-Cre; Kindlin-2^fl/fl^* mice (adipocyte-specific Kindlin-2 knockout, hereafter referred to as KKO), while Cre-negative littermates served as controls. Three-month-old female mice then underwent DMM surgery to induce OA (Fig. 1A). Two months post-surgery, microCT analysis revealed that loss of adipocyte Kindlin-2 markedly mitigated OA progression, as evidenced by a significant reduction in osteophyte formation compared to controls (Fig. 1B-G). S&F staining further demonstrated preserved cartilage integrity, near-normal joint architecture, and diminished subchondral bone sclerosis Kindlin-2–deficient mice. Consistently, adipocyte-specific Kindlin-2 deficiency substantially lowered Osteoarthritis Research Society International (OARSI) scores^48^ and increased articular cartilage thickness, indicating delayed OA progression, whereas control mice displayed severe cartilage matrix degradation (Fig. 1H-K). IF staining corroborated these findings (Fig. 1L-M).

**Figure 1.**
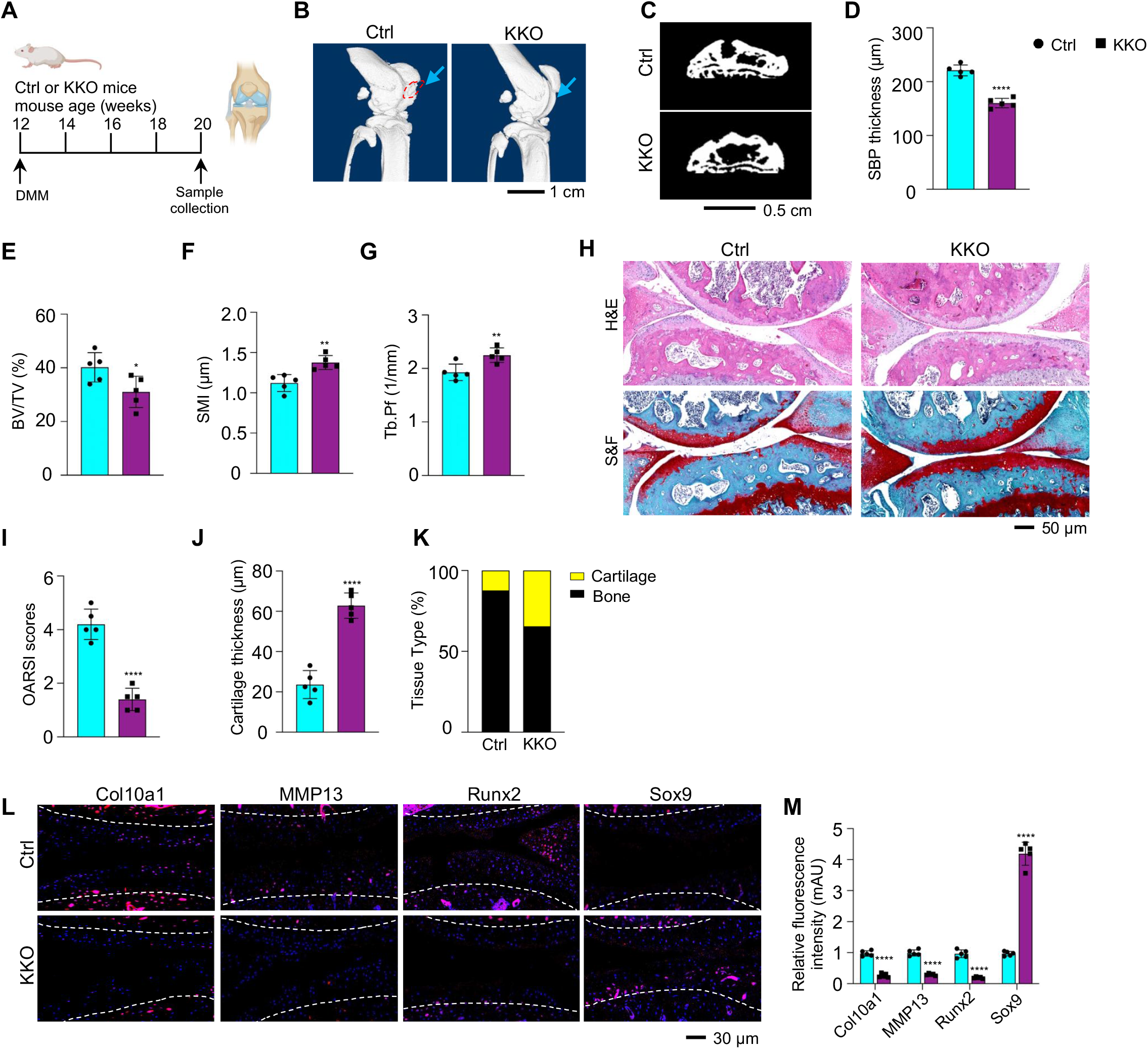
Adipocyte-specific deletion of Kindlin-2 attenuates OA progression in a surgically induced female murine OA model. **(A)** Experimental design: Adipocyte-specific Kindlin-2 knockout (KKO) and littermate control mice underwent destabilization of the medial meniscus (DMM) surgery at 12 weeks of age, and tissues were harvested 8 weeks post-surgery. **(B)** Representative 3D microCT reconstructions of knee joints showing subchondral osteophyte formation (arrows). Scale bar, 1 cm. **(C-G)** Representative 2D coronal microCT images **(C)** and quantification of subchondral bone trabecular thickness **(D)**, Bone Volume Fraction, BV/TV **(E)**, Structure Model Index, SMI **(F)**, Trabecular Bone Pattern Factor, Tb.Pf (**G**), 8 weeks post-DMM. Scale bar, 0.5 cm. **(H)** Representative hematoxylin and eosin (H&E) and safranin O/fast green (S&F)-stained sections of knee joints 8 weeks post-DMM. Scale bar, 50 μm. **(I-K)** Quantification of OARSI scores **(I)**, average articular cartilage thickness **(J)**, and cartilage-to-bone area ratio **(K)** from S&F-stained sections. **(L, M)** Representative immunofluorescence (IF) staining **(L)** and quantification **(M)** of Col10a1, Runx2, MMP13, and Sox9 in articular cartilage. Scale bar, 30 μm. n = 5 mice per group. *P < 0.05, **P < 0.01, ***P < 0.001, ****P < 0.0001, versus controls. Data were analyzed by student’s *t* test, followed by Tukey’s post hoc test. Data are expressed as the mean ± standard deviation (sd).

### Adipocyte-specific Kindlin-2 deficiency attenuates age-associated osteoarthritis

Next, we assessed whether adipocyte-specific loss of Kindlin-2 confers protection against age-associated OA. Experiments in 24-month-old mice revealed that KKO mice exhibited significantly slower OA progression compared to controls, with minimal detectable joint lesions. MicroCT analysis showed substantial increases in osteophyte formation and subchondral bone thickness in control mice, whereas KKO mice displayed no such changes (Fig. 2A-F). S&F staining further demonstrated preserved cartilage matrix and subchondral bone architecture in KKO mice. Consistently, OARSI scores were significantly lower in KKO mice, indicating attenuated disease severity (Fig. 2G-I). Quantitative histomorphometry revealed increased cartilage volume fractions in KKO joints, further supporting a protective effect (Fig. 2J). IF and IHC staining showed reduced expression of cartilage catabolic markers (Col10a1 Runx2 and MMP13) and enhanced expression of cartilage anabolic markers (Sox9 and Acan) in KKO mice (Fig. 2K-N). Collectively, these data indicate that adipocyte Kindlin-2 deficiency mitigates age-related OA progression.

**Figure 2.**
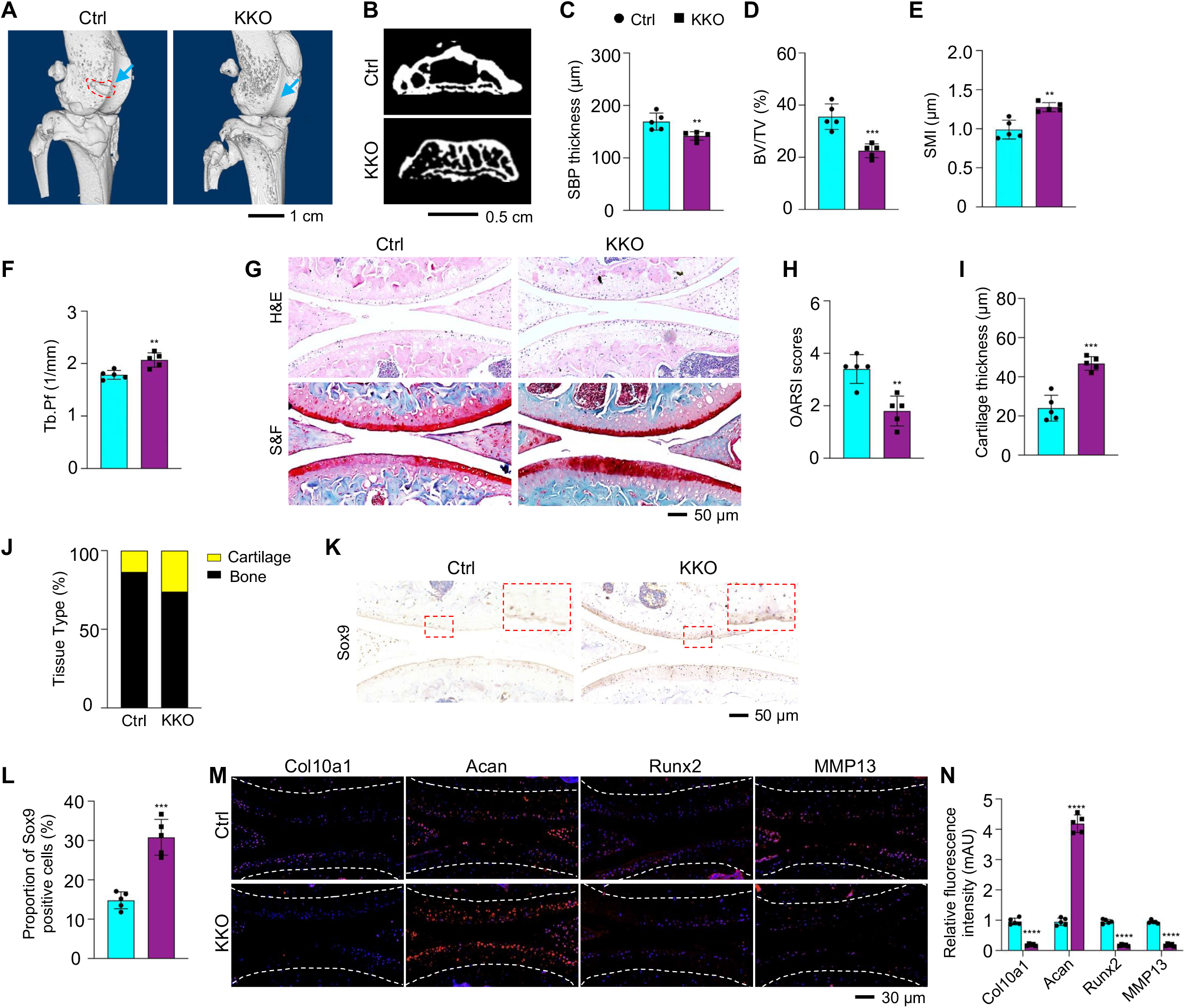
Adipocyte-specific Kindlin-2 deletion mitigates age-associated OA progression in female mice. **(A)** Representative 3D microCT reconstructions of knee joints from 24-month-old mice, showing subchondral osteophyte formation (arrows). Scale bar, 1 cm. **(B, C)** Representative 2D coronal microCT images **(B)** and quantification of subchondral bone trabecular thickness **(C)**, Bone Volume Fraction, BV/TV **(D)**, Structure Model Index, SMI **(E)**, Trabecular Bone Pattern Factor, Tb.Pf (**F**). Scale bar, 0.5 cm. **(G)** Representative H&E and S&F-stained sections of knee joints. Scale bar, 50 μm. **(H-J)** Quantification of OARSI scores **(H)**, average articular cartilage thickness **(I)**, and cartilage-to-bone area ratio **(J)** from S&F-stained sections. **(K, L)** Representative IHC staining **(K)** and quantification **(L)** of Sox9 in articular cartilage. Scale bar, 50 μm. **(M, N)** Representative IF staining **(M)** and quantification **(N)** of Col10a1, Acan, Runx2, and MMP13 in articular cartilage. Scale bar, 30 μm. n = 5 mice per group. *P < 0.05, **P < 0.01, ***P < 0.001, ****P < 0.0001, versus controls. Data were analyzed by student’s *t* test, followed by Tukey’s post hoc test. Data are expressed as the mean ± standard deviation (sd).

### Adipocyte-specific Kindlin-2 deficiency mitigates osteoarthritis via inflammatory reprogramming

Adipose tissue, as a key endocrine organ, profoundly influences systemic immunity, and adipose inflammation has been implicated in modulating OA progression^27^. To interrogate the pathways affected by aging and obesity in adipose tissue, we performed pathway enrichment analysis using publicly available datasets and found that inflammation-related pathways were predominantly altered (Fig.S2A-B), highlighting the central role of adipose tissue in mediating inflammatory responses. RNA transcriptome analysis of adipose tissue secreted factors further revealed significant differences in inflammation-related pathways between KKO and control mice (Fig. 3A-B), prompting a detailed investigation of adipose inflammatory status. RT-qPCR and IF staining demonstrated that Kindlin-2 deficiency markedly increased the expression of anti-inflammatory factors, including IL1ra and IL10, while suppressing pro-inflammatory factors such as IL1 and TNFα (Fig. 3C-E). Consistent with these tissue-level findings, serum and synovial fluid ELISA analyses confirmed a systemic shift toward anti-inflammatory cytokines in KKO mice (Fig. 3F-K).

**Figure 3.**
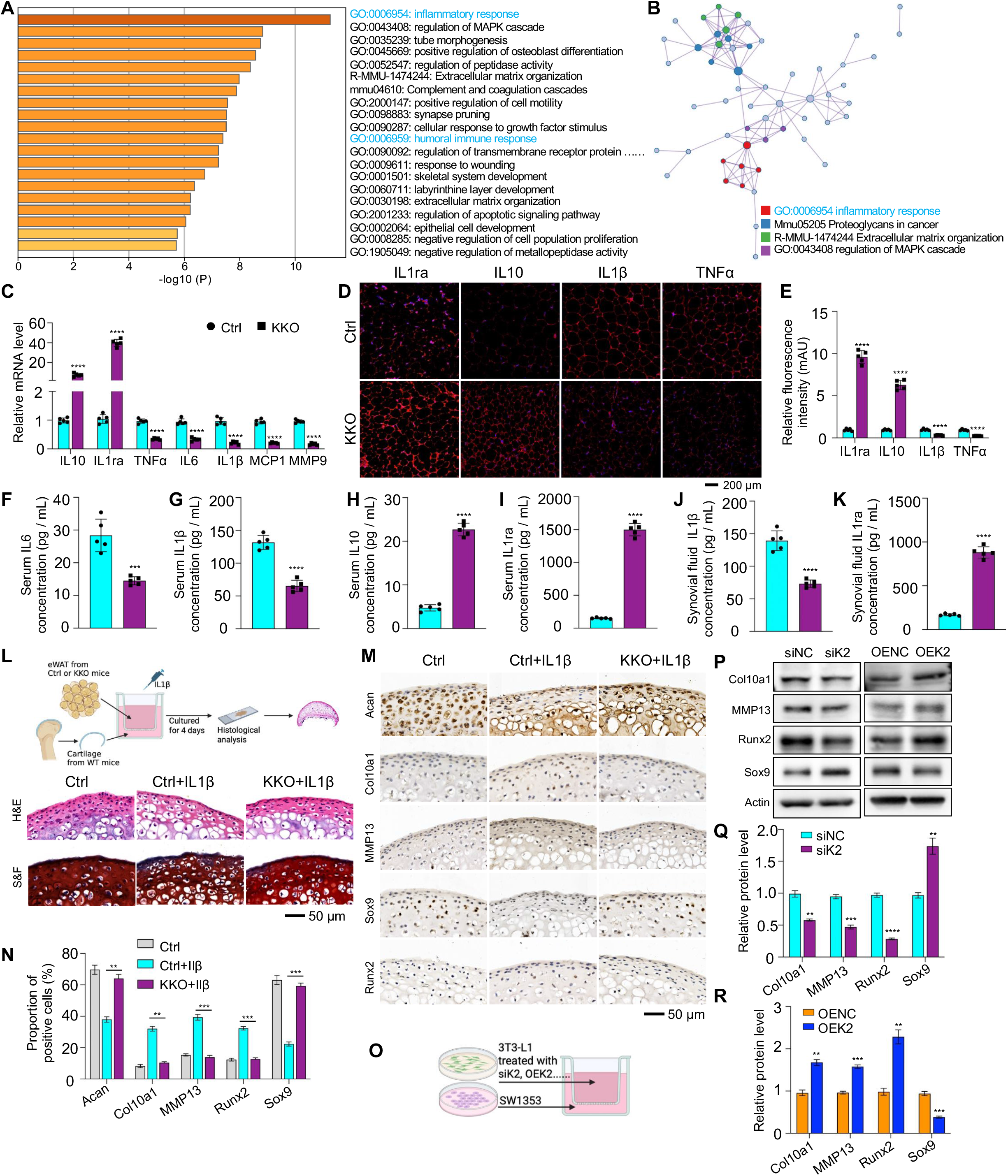
Adipocyte-specific deletion of Kindlin-2 modulates OA progression via inflammation reprogramming. **(A, B)** Pathway enrichment analysis of visceral adipose tissue from Kindlin-2 adipocyte-specific knockout (KKO) mice. **(C)** RT-qPCR analysis of pro- and anti-inflammatory factors in adipose tissue from KKO and control mice, n = 5 mice per group. **(D, E)** Representative IF staining (**D**) and quantification (**E**) of inflammation-associated factors in adipose tissue from KKO and control mice. Scale bar, 200 μm, n = 5 mice per group. **(F-K)** Serum and synovial fluid cytokine levels assessed by ELISA. n = 5 mice per group. **(L)** Schematic diagram and representative histological (H&E and S&F) of of the adipose-cartilage co-culture model. Scale bar, 50 μm. n = 3 mice per group. **(M-N)** Representative IHC staining of cartilage explants in the co-culture system. Scale bar, 50 μm. **(O)** Schematic diagram of the 3T3-L1-SW1353 co-culture system. **(P-R)** Western blot analysis of chondrocyte marker gene expression in SW1353 cells co-cultured with siK2- or OEK2-transfected 3T3-L1 cells. n = 3 biologically independent experiments. *P < 0.05, **P < 0.01, ***P < 0.001, ****P < 0.0001, versus controls. Data were analyzed by student’s *t* test, followed by Tukey’s post hoc test. Data are expressed as the mean ± standard deviation (sd).

To assess the functional impact on cartilage, we co-cultured visceral adipose tissue (eWAT) with wild-type mouse cartilage explants. Adipose tissue from KKO mice conferred robust protection against inflammatory factor–induced cartilage degradation compared with adipose tissue from control mice, preserving cartilage integrity and enhancing matrix synthesis (Fig. 3L-N). Furthermore, siRNA-mediated Kindlin-2 knockdown in 3T3-L1 adipocyte precursors increased anti-inflammatory cytokines and decreased pro-inflammatory cytokines, whereas Kindlin-2 overexpression elicited the opposite effects (Fig. S2C-F). Using a Transwell co-culture system, we further observed that Kindlin-2 knockdown in adipocytes reduced cartilage catabolic gene expression and promoted anabolic gene expression in co-cultured human SW1353 chondrocyte-like cells, with reciprocal effects upon Kindlin-2 overexpression (Fig. 3O-R).

Together, these results demonstrate that adipocyte-specific Kindlin-2 deficiency attenuates OA progression by reprogramming adipose tissue toward an anti-inflammatory state, thereby mitigating inflammation-driven cartilage damage.

### Kindlin-2 regulates adipose inflammation via TFEB-mediated control of autophagic flux

Autophagy, the cellular process for degrading and recycling intracellular components, is for lipolysis. In adipose tissue, this process-termed lipophagy-regulates adipocyte hypertrophy and adipose inflammation^40,41,49,50^. By clearing damaged organelles and intracellular debris, autophagy limits the release of pro-inflammatory mediators, thereby mitigating adipose inflammation. Moreover, autophagy governs adipocyte differentiation and lipid metabolism, contributing to adipose tissue homeostasis and protection against chronic inflammation^50–52^. Given that adipocyte-specific deletion of Kindlin-2 reduces lipohypertrophy and reprograms adipose tissue toward an anti-inflammatory state, we investigated whether autophagy was altered in KKO adipose tissue. IF staining and WB revealed markedly elevated levels of the autophagy markers LC3B-II and P62 in KKO adipose tissue compared with controls (Fig. S3A-C), consistent with RNA-level changes validated by RT-qPCR (Fig. S3D). IHC staining further demonstrated a significant upregulation of TFEB, a master regulator of autophagy^35^, in KKO adipose tissue (Fig. 4A-B), suggesting that TFEB-mediated autophagy may underpin Kindlin-2–driven inflammatory reprogramming. Consistently, Kindlin-2 knockdown increased TFEB protein abundance without affecting mRNA levels, whereas Kindlin-2 overexpression suppressed TFEB expression (Fig. 4C-F, Fig. S3E-F). IF staining further revealed that Kindlin-2 deficiency not only elevated TFEB protein levels but also promoted its nuclear translocation, a key step for transcriptional activation (Fig. 4G–H)^35,49^.

**Figure 4.**
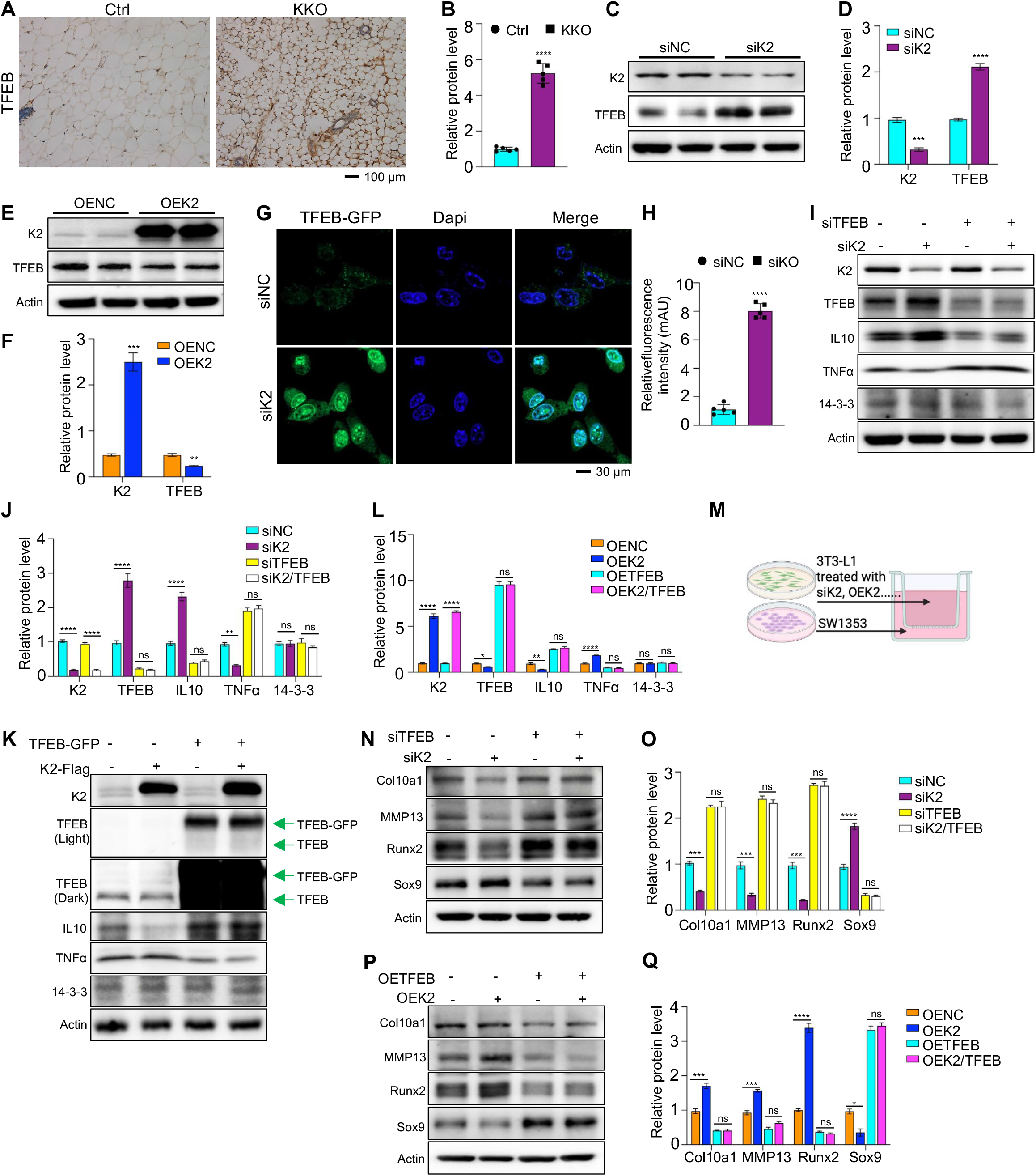
Kindlin-2 deficiency promotes inflammation reprogramming through enhanced TFEB expression and nuclear translocation. **(A, B)** Representative IHC staining and quantification of TFEB in eWAT from KKO and control mice. Scale bar, 100 μm. n = 5 mice per group. **(C-F)** Western blot analysis of TFEB protein levels in 3T3-L1 cells following Kindlin-2 knockdown (siK2) or overexpression (OEK2). n = 3 biologically independent experiments. **(G, H)** Confocal imaging and quantification of TFEB-GFP nuclear translocation in 3T3-L1 cells after siK2 treatment. Scale bar, 30 μm. n = 5 biologically independent experiments. **(I, J)** Western blot analysis of inflammatory mediators in 3T3-L1 cells subjected to siK2 and/or TFEB knockdown. n = 3 biologically independent experiments. **(K, L)** Western blot analysis of inflammatory mediators in 3T3-L1 cells following OEK2 and/or TFEB overexpression. n = 3 biologically independent experiments. **(M)** Schematic representation of the 3T3-L1–SW1353 co-culture system. **(N, O)** Western blot analysis of chondrocyte marker expression in SW1353 cells co-cultured with siK2- and/or siTFEB-transfected 3T3-L1 cells. n = 3 biologically independent experiments. **(P, Q)** Western blot analysis of chondrocyte marker expression in SW1353 cells co-cultured with OEK2- and/or OETFEB-transfected 3T3-L1 cells. n = 3 biologically independent experiments. *P < 0.05, **P < 0.01, ***P < 0.001, ****P < 0.0001, versus controls. Data were analyzed by student’s *t* test for two-group comparisons and one-way ANOVA for multi groups, followed by Tukey’s post hoc test. Data are expressed as the mean ± standard deviation (sd).

To test whether the cartilage-protective effect of adipocyte Kindlin-2 deficiency depends on TFEB, we silenced Kindlin-2 with siRNA in adipocyte precursor cells. This markedly increased TFEB expression and reprogrammed cells toward an anti-inflammatory phenotype. Simultaneous TFEB knockdown abolished this reprogramming, restoring a pro-inflammatory state, whereas TFEB overexpression produced the opposite effect (Fig. 4I-L). Co-culture experiments confirmed that TFEB knockdown blocked the cartilage-protective effect of Kindlin-2 deficiency, while TFEB overexpression rescued cartilage integrity compromised by Kindlin-2 overexpression (Fig. 4M-Q).

Together, these findings indicate that the protective effect of adipocyte Kindlin-2 deficiency on cartilage is mediated through TFEB-dependent inflammation reprogramming of adipose tissue.

### Kindlin-2 controls TFEB stability to govern autophagy and inflammatory reprogramming

Our previous results indicated that Kindlin-2 regulates TFEB at the protein level. To elucidate the underlying mechanism, we first assessed their spatial distribution. IF staining revealed clear subcellular colocalization of Kindlin-2 and TFEB (Fig. 5A). Co-immunoprecipitation (Co-IP) further confirmed a direct protein–protein interaction (Fig. 5B-C). As TFEB stability is known to be regulated by phosphorylation, which promotes cytoplasmic sequestration through 14-3-3 binding and subsequent degradation^35,49^, we next explored whether Kindlin-2 is part of this regulatory complex. Indeed, Co-IP demonstrated the presence of a ternary complex containing TFEB, Kindlin-2, and 14-3-3 (Fig. 5D).

**Figure 5.**
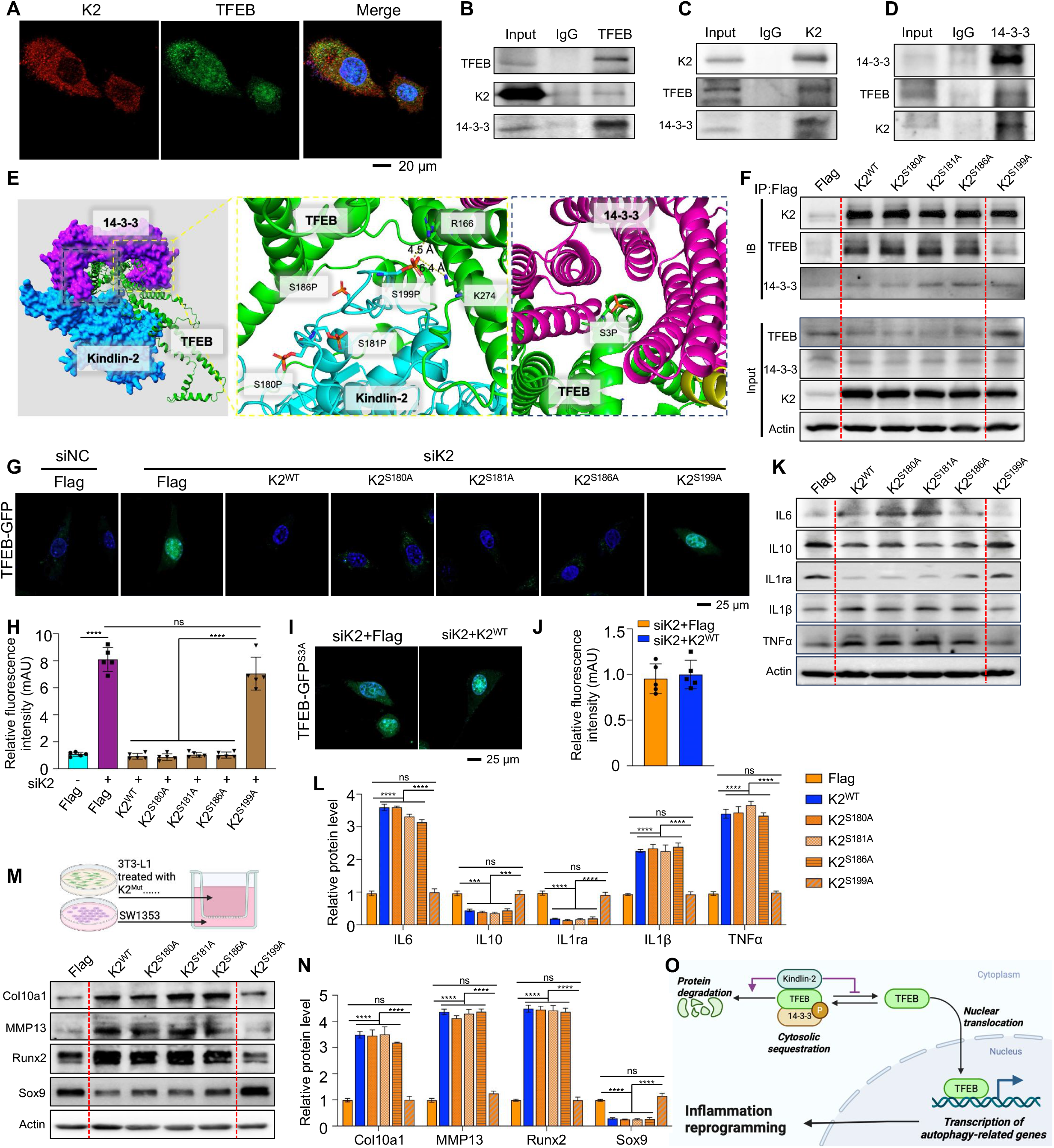
Kindlin-2 interacts with TFEB to regulate inflammation reprogramming and cartilage homeostasis. **(A)** Confocal imaging showing the co-localization between TFEB and Kindlin-2 in 3T3-L1 cells. scale bar, 20 µm. **(B-D)** Co-immunoprecipitation (Co-IP) experiments demonstrating protein-protein interactions among Kindlin-2, TFEB, and 14-3-3. **(E)** Predicted structure of the Kindlin-2/TFEB/14-3-3 complex and key binding sites generated by AlphaFold. **(F)** Co-IP assays examining the interaction between TFEB and different Kindlin-2 mutants. **(G, H)** Confocal imaging and quantification of TFEB-GFP localization in siK2-treated 3T3-L1 cells expressing various Kindlin-2 mutants. Scale bar, 30 µm. n = 5 biologically independent experiments. **(I, J)** Confocal imaging and quantification of phospho-resistant TFEB-GFP in siK2-treated 3T3-L1 cells with or without Kindlin-2 overexpression. Scale bar, 30 µm. n = 5 biologically independent experiments. **(K, L)** Western blot analysis and quantification of inflammatory mediators in 3T3-L1 cells overexpressing different Kindlin-2 mutants. n = 3 biologically independent experiments. **(M, N)** Western blot analysis of chondrocyte marker expression in SW1353 cells co-cultured with 3T3-L1 cells expressing different Kindlin-2 mutants. n = 3 biologically independent experiments. (**O**) The schematic illustration of the mechanism demonstrated in this study. *P < 0.05, **P < 0.01, ***P < 0.001, ****P < 0.0001, versus controls. Data were analyzed by one-way ANOVA, followed by Tukey’s post hoc test. Data are expressed as the mean ± standard deviation (sd).

Using AlphaFold, we modeled the structure of the Kindlin-2/TFEB/14-3-3 complex and identified a “hand-shaped” configuration in which Kindlin-2 and two 14-3-3 molecules form a stabilizing scaffold that encloses TFEB (Fig. 5E). This interaction was mediated by the N-terminal domain of TFEB and the aa170–200 region of Kindlin-2. Notably, the TFEB N terminus harbors a well-established phosphorylation site at Ser3^49^ which is critical for its nuclear export. The Kindlin-2 aa170–200 region contains multiple serine residues (Ser180, Ser181, Ser186, and Ser199) that are highly susceptible to phosphorylation^53^. The structural model further predicted that phosphorylation of Kindlin-2 at Ser199 establishes an electrostatic interaction with a positively charged epitope of TFEB (Fig. 5E). To test this prediction, we generated alanine substitutions to block phosphorylation. Strikingly, the Kindlin-2^S199A^ mutant lost its ability to bind TFEB but retained its interaction with 14-3-3 (Fig. 5F). IF staining confirmed that Kindlin-2 depletion increased TFEB expression and nuclear localization upon, which was restored by overexpression of FLAG-Kindlin-2 but not by the S199A mutant (Fig. 5G-H). Moreover, mutation of the TFEB Ser3 site abolished Kindlin-2-mediated regulation of TFEB nuclear translocation (Fig. 5I-J). Functionally, the Kindlin-2^S199A^ mutant also failed to promote inflammatory factor expression in adipocyte precursors or to mediate downstream effects on cartilage (Fig. 5K-N).

Collectively, these findings demonstrate that Kindlin-2 promotes TFEB cytoplasmic retention and degradation by forming a ternary complex with TFEB and 14-3-3 proteins (Fig. 5O). Thus, Kindlin-2 serves as a key post-translational regulator of TFEB stability and function.

### Adipocyte-specific TFEB deletion abrogates the cartilage-protective effects of Kindlin-2 deficiency in mice

To determine whether the cartilage-protective effects of adipocyte Kindlin-2 deficiency are mediated by TFEB *in vivo*, we generated adipocyte-specific TFEB knockout (TKO) and adipocyte-specific TFEB/Kindlin-2 double knockout (DKO) mice. At 3 months of age, mice were subjected to DMM surgery, and tissues were collected 6 weeks later (Fig. 6A). Consistently, adipocyte Kindlin-2 deficiency markedly attenuated DMM-induced osteophyte formation and subchondral bone thickening (Fig. 6B-D), whereas this protective effect was completely abolished by concomitant TFEB deletion (Fig. 6B-D). H&E and S&F staining also demonstrated significantly reduced OARSI scores in KKO mice, while TFEB deletion-either alone or combined with Kindlin-2 deficiency-resulted in a pronounced increase in OARSI scores (Fig. 6E-F). Similarly, adipocyte Kindlin-2 deletion significantly increased articular cartilage thickness and the cartilage-to-subchondral bone ratio, whereas TFEB deletion effectively reversed this effect (Fig. 6G-H). Moreover, IHC and IF staining further revealed decreased expression of catabolic markers (Col10a1, MMP13, Runx2) and increased expression of anabolic markers (Sox9, Acan) in KKO mice, effects that were abrogated by TFEB deletion (Fig. 6I-L). Together, these findings demonstrate that the cartilage-protective effects of adipocyte Kindlin-2 deficiency depend on TFEB, while adipocyte TFEB deficiency accelerates OA progression. It is worth noting that the anti-inflammatory phenotype observed in KKO mice was also reversed by adipocyte-specific TFEB deletion (Fig. S4).

**Figure 6.**
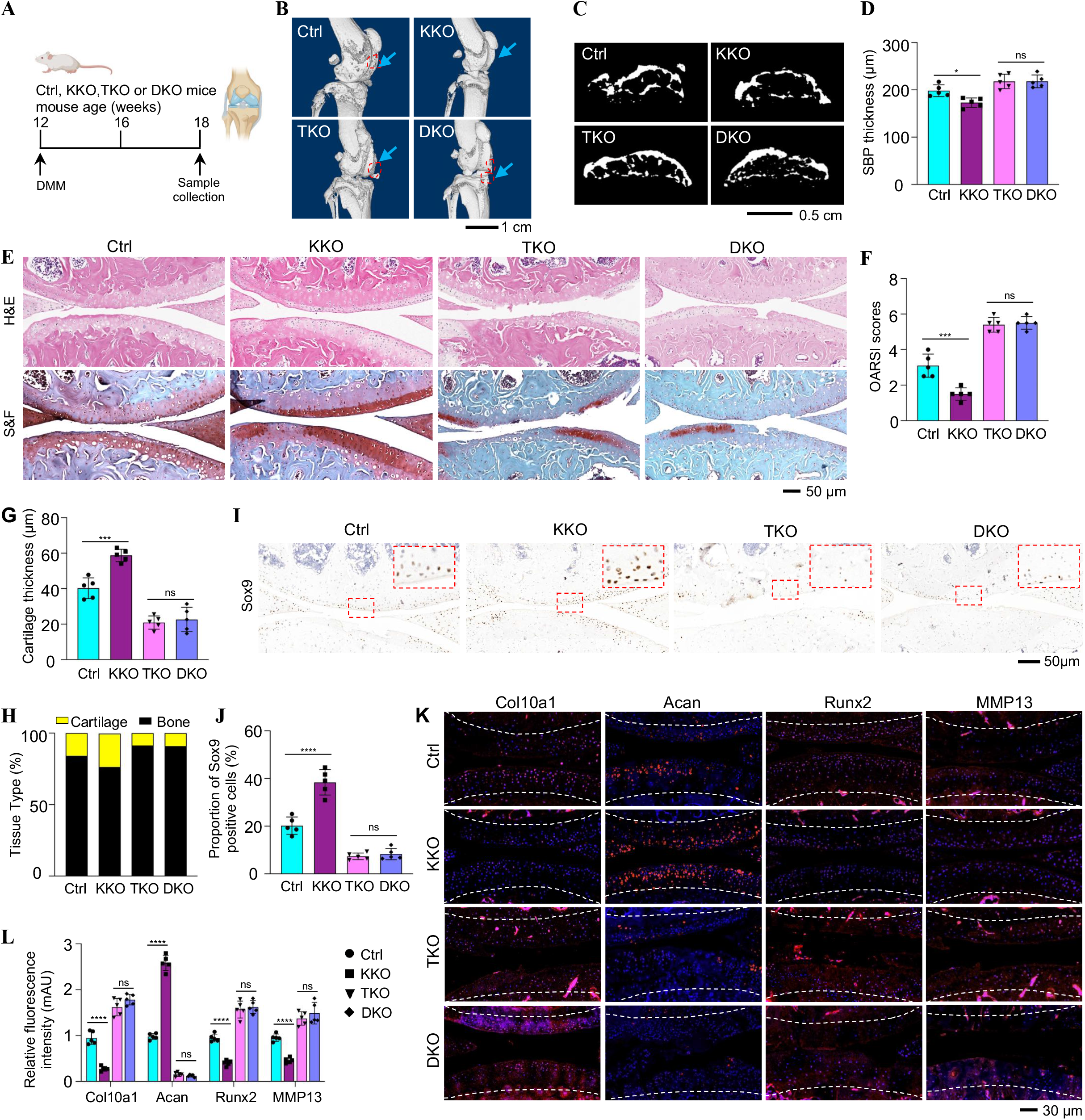
Adipocyte-specific Kindlin-2 deletion protects against OA progression *in vivo* through a TFEB-dependent mechanism in male. **(A)** Experimental design: Adipocyte-specific Kindlin-2 knockout (KKO), TFEB knockout (TKO), double knockout (DKO), and control mice underwent destabilization of the medial meniscus (DMM) surgery at 12 weeks of age, and tissues were harvested 6 weeks post-surgery. **(B)** Representative 3D microCT reconstructions of knee joints showing subchondral osteophyte formation (arrows). Scale bar, 1 cm. **(C, D)** Representative 2D coronal microCT images **(C)** and quantification of trabecular thickness in subchondral bone **(D)** at 8 weeks post-DMM. Scale bar, 0.5 cm. **(E)** Representative H&E and S&F-stained sections of knee joints 6 weeks post-DMM. Scale bar, 50 μm. **(F-H)** Quantification of OARSI scores **(F)**, average articular cartilage thickness **(G)**, and cartilage-to-bone area ratio **(H)** from S&F-stained sections. **(I, J)** Representative IHC staining **(I)** and quantification **(J)** of Sox9 in articular cartilage. Scale bar, 50 μm. **(K, L)** Representative IF staining **(K)** and quantification **(L)** of Col10a1, Acan, Runx2, and MMP13 in articular cartilage. Scale bar, 30 μm. n = 5 mice per group. *P < 0.05, **P < 0.01, ***P < 0.001, ****P < 0.0001, versus controls. Data were analyzed by one-way ANOVA, followed by Tukey’s post hoc test. Data are expressed as the mean ± standard deviation (sd).

**Figure 7.**
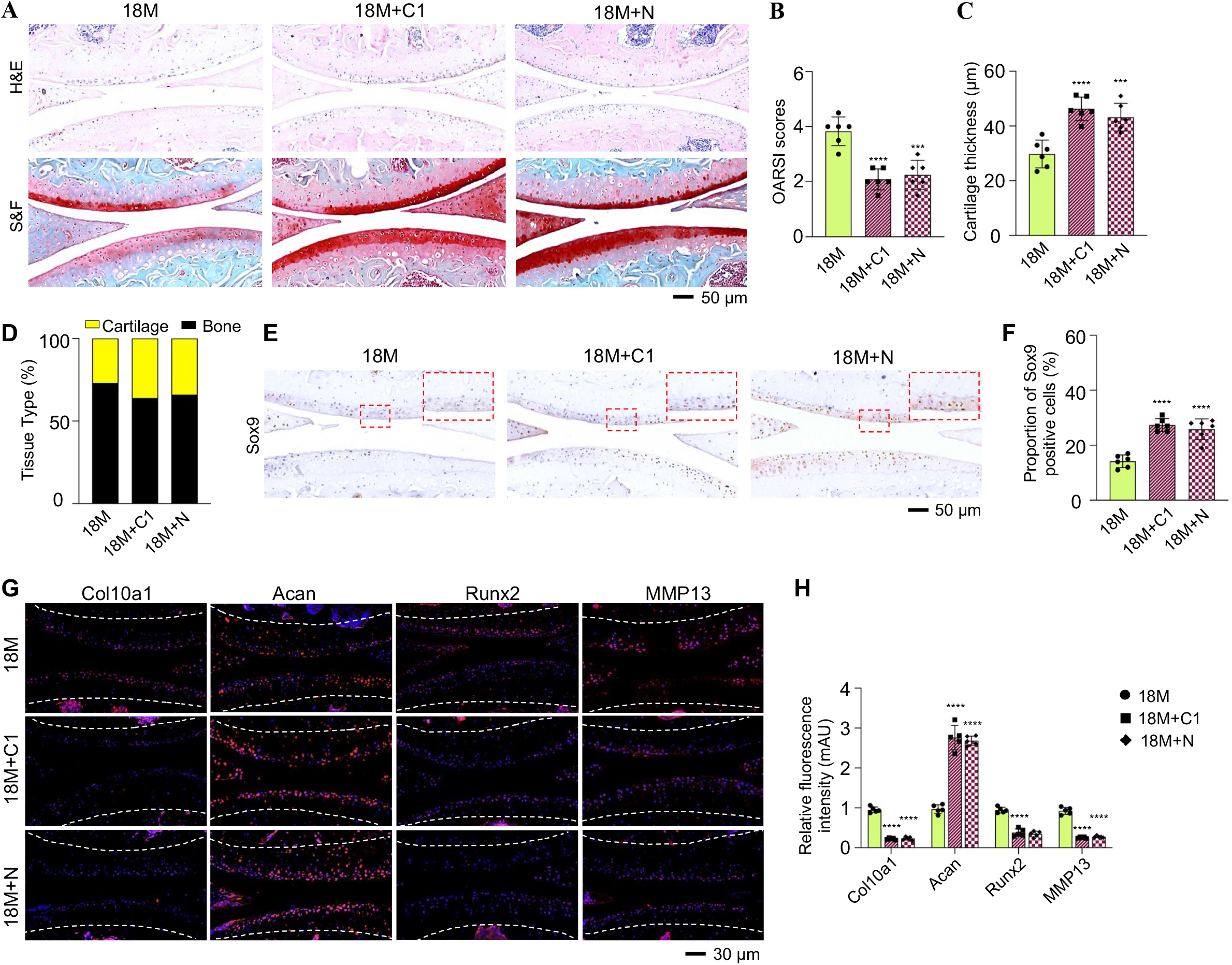
Activation of adipocyte TFEB attenuates age-associated OA in male. **(A)** Representative H&E and S&F-stained sections of knee joints 8 weeks post-DMM. Scale bar, 50 μm. **(B-D)** Quantification of OARSI scores **(B)**, average articular cartilage thickness **(C)**, and cartilage-to-bone area ratio **(D)** from S&F-stained sections. **(E, F)** Representative IHC staining **(E)** and quantification **(F)** of Sox9 in articular cartilage. Scale bar, 50 μm. **(G, H)** Representative IF staining **(J)** and quantification **(H)** of Col10a1, Acan, Runx2, and MMP13 in articular cartilage. Scale bar, 30 μm. n = 5 mice per group. *P < 0.05, **P < 0.01, ***P < 0.001, ****P < 0.0001, versus controls. Data were analyzed by one-way ANOVA, followed by Tukey’s post hoc test. Data are expressed as the mean ± standard deviation (sd).

We further validated that TFEB activation induced by adipocyte-specific Kindlin-2 deletion is both necessary and sufficient to suppress OA progression. To this end, we employed curcumin analog C1^44^ (C1), a well-characterized TFEB activator, in mouse models. The results showed that KKO mice treated with C1 did not exhibit additional protection against OA beyond that already conferred by Kindlin-2 deletion alone. Both C1 treatment and KKO independently produced marked improvements in pathological scores compared to controls (Fig. S5A-D), while IHC and IF analyses confirmed that C1 treatment did not further enhance the protective phenotype in KKO mice (Fig. S5E-H). Consistently, adipose tissue inflammation displayed parallel outcomes (Fig. S6). Collectively, these findings demonstrate that either TFEB activation resulting from adipocyte Kindlin-2 deletion or pharmacological activation of TFEB alone is sufficient to effectively attenuate DMM-induced OA progression.

### TFEB activation mitigates DMM-induced osteoarthritis progression in obese *ob/ob* **mice**

We then evaluated whether pharmacological activation of TFEB could mitigate OA progression in obesity stats. To this end, we employed C1 and found that C1 administration robustly suppressed DMM-induced OA progression in obese ob mice (Fig. S7A-D). Histological evaluation by S&F staining revealed that C1-treated mice displayed preserved articular cartilage integrity and improved subchondral bone architecture compared with controls (Fig. S7A-D). Consistently, IHC and IF staining demonstrated a marked reduction in the catabolic marker (Col10a1, Runx2 and MMP13) and a concomitant increase in the anabolic marker (Acan and Sox9) in the C1-treated group (Fig. S7E-H). Consistent with our expectations, this protective effect was attributable to the shift in adipose tissue inflammation from a pro-inflammatory to an anti-inflammatory phenotype, with TFEB activation serving as the driving mechanism underlying this change (Fig. S7I-P). As IHC staining confirmed pronounced nuclear activation of TFEB in response to C1 treatment (Fig. S7K-L).

Collectively, these findings together with the findings from KKO mice indicate that pharmacological activation of adipocyte TFEB confers robust protection against OA progression in the context of obesity.

### TFEB activation mitigates age-related osteoarthritis pathology

OA represents a prevalent age-related disease. Building upon our prior findings, we utilized TFEB agonists to investigate whether TFEB activation ameliorates age-related OA. The results reveal that treatment with C1 or naringenin (N), established TFEB agonists^43–45^, sufficiently attenuated the progression of age-related OA. Histopathological assessment via H&E and S&F staining demonstrated that both C1- and N-treated groups exhibited markedly reduced OA pathological scores and better-preserved cartilage architecture compared to control group (Fig. 8A-D). Consistently, IHC and IF analyses indicated that TFEB activation suppressed key cartilage degradation markers (MMP13, Runx2 and Col10a1) and enhanced expression of cartilage anabolic markers (Acan and Sox9) (Fig. 8E-H). Crucially, and in alignment with our preceding results, these ameliorative phenotypes correlated with robust adipose tissue immune reprogramming (Fig. S8).

**Figure 8.**
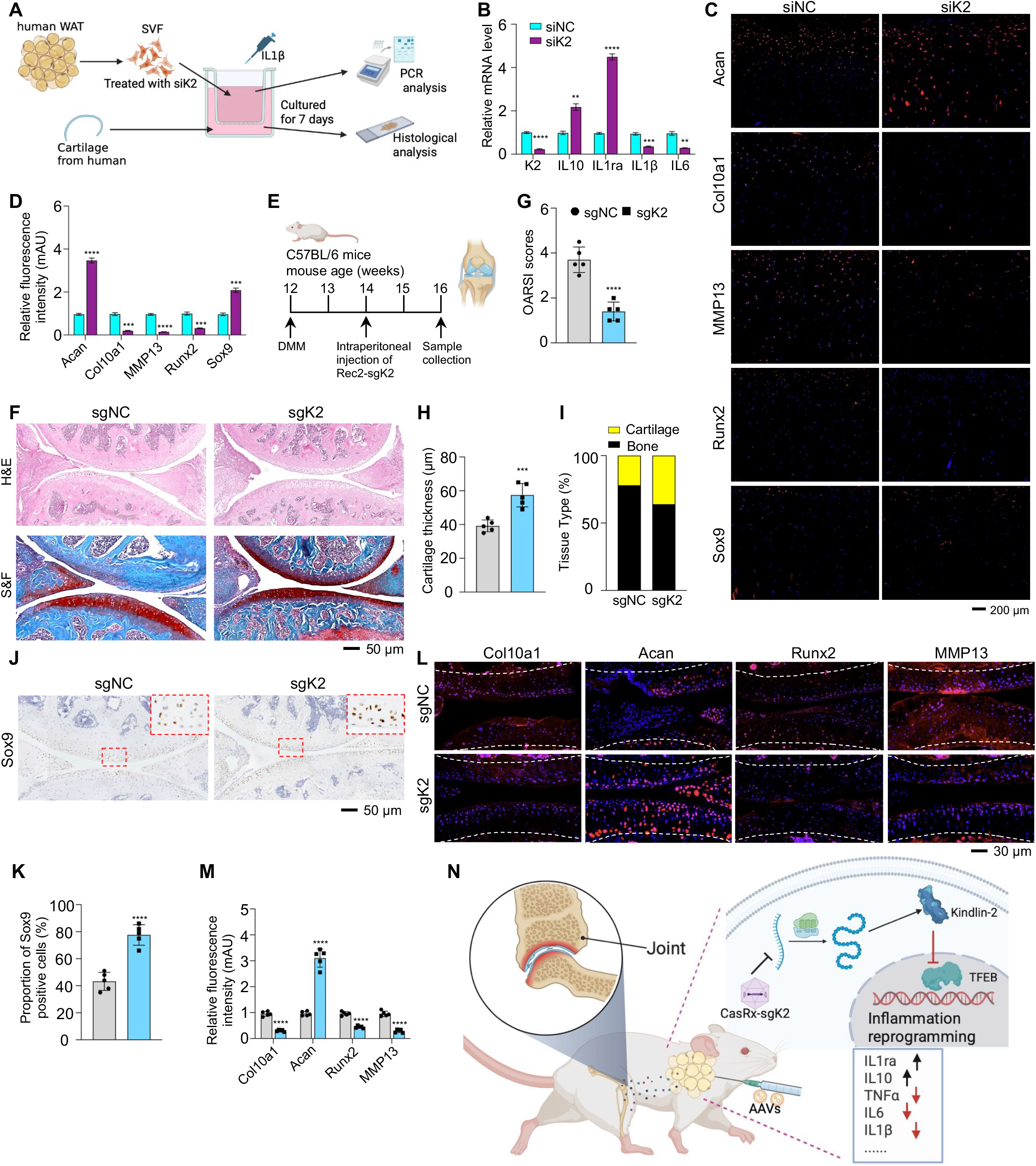
Adipocyte-specific *Kindlin-2* mRNA editing mitigates OA progression and represents a potential therapeutic strategy in female. **(A)** Schematic representation of the co-culture system using human donor-derived adipose tissue and cartilage explants. **(B)** RT-qPCR analysis of inflammatory cytokine expression in stromal vascular fraction (SVF) cells following Kindlin-2 knockdown. n = 3 biologically independent experiments. **(C, D)** Representative IF staining (**C**) and quantification (**D**) of cartilage marker expression in human cartilage explants after co-culture. Scale bar, 200 µm. n = 3 biological replicates. **(E)** Experimental design: Wild-type C57BL/6 mice underwent destabilization of the medial meniscus (DMM) surgery at 12 weeks of age, and 2 weeks later, mice were injected with control guide RNA (sgNC) or Kindlin-2-specific guide RNA (sgK2) intraperitoneally; tissues were harvested 4 weeks post-surgery. **(F)** Representative H&E and S&F-stained sections of knee joints 4 weeks post-DMM. Scale bar, 50 μm. **(G-I)** Quantification of OARSI scores **(G)**, average articular cartilage thickness **(H)**, and cartilage-to-bone area ratio **(I)** from S&F-stained sections. **(J, K)** Representative IHC staining **(J)** and quantification **(K)** of Sox9 in articular cartilage. Scale bar, 50 μm. **(L, M)** Representative IF staining **(L)** and quantification **(M)** of Col10a1, Acan, Runx2, and MMP13 in articular cartilage. Scale bar, 30 μm. n = 5 mice per group. **(N)** Schematic illustration of adipocyte-specific *Kindlin-2* mRNA editing as a therapeutic strategy for OA. *P < 0.05, **P < 0.01, ***P < 0.001, ****P < 0.0001, versus controls. Data were analyzed by student’s *t* test, followed by Tukey’s post hoc test. Data are expressed as the mean ± standard deviation (sd).

### CasRx-mediated mRNA editing of adipocyte Kindlin-2 mitigates osteoarthritis progression in mice

To further elucidate the regulatory role of adipocyte Kindlin-2 in OA, we first performed co-culture experiments using adipose tissue and cartilage explants from human donors. Adipocyte progenitor cells were isolated and subjected to Kindlin-2 knockdown via siRNA, followed by co-culture with healthy cartilage in the presence of IL-1β (Fig. 8A). Consistent with the findings from mouse models, silencing of Kindlin-2 in human adipocyte progenitors markedly increased the production of anti-inflammatory factors while suppressing pro-inflammatory mediators (Fig. 8B). Importantly, cartilage explants co-cultured with siK2-treated cells exhibited a more preserved chondrocytic phenotype, characterized by significant upregulation of anabolic marker genes associated with cartilage synthesis and concomitant downregulation of catabolic marker genes linked to cartilage degradation, relative to cartilage co-cultured with siNC-treated adipocyte progenitors (Fig. 8C-D). We next explored whether selective targeting of adipocyte Kindlin-2 could confer therapeutic benefit in OA. To this end, we employed CasRx-mediated mRNA editing^54^ with adipocyte-targeted AAV vectors carrying Kindlin-2–specific sgRNAs (sgK2)^55^. OA was induced in mice by DMM surgery, followed by intraperitoneal injection of AAV-sgK2 (Fig. 8E). AAVs carrying CasRx-sgK2 effectively knocked down Kindlin-2 expression in adipose tissue, particularly in eFAT, without affecting other organs. Moreover, this knockdown effect remained highly effective throughout the 12-week period following injection (Fig. S9A-B). One month later, histological assessment demonstrated that adipocyte-specific *Kindlin-2* mRNA editing markedly attenuated OA progression (Fig. 8F-I). S&F staining revealed preservation of articular cartilage integrity and reduced subchondral bone thickening in sgK2-treated mice (Fig. 8F). Consistently, IHC and IF staining showed a significant reduction in catabolic markers (Col10a1, MMP13 and Runx2) alongside enhanced expression of anabolic markers (Acan and Sox9) (Fig. 8J-M). Moreover, adipocyte Kindlin-2 editing promoted TFEB activation, elevated anti-inflammatory mediators, and suppressed pro-inflammatory mediators (Fig. S9C-J).

Collectively, these findings identify adipocyte Kindlin-2 as a promising therapeutic target, and CasRx-mediated mRNA editing as an effective strategy to mitigate OA progression (Fig. 8N).

## Discussion

OA is a prevalent and debilitating joint disease that significantly contributes to disability worldwide. A strong association between OA and obesity has been consistently observed in clinical studies; however, the molecular mechanisms linking obesity to OA pathogenesis remain incompletely understood and, in some aspects, controversial. While one prevailing view attributes OA primarily to mechanical overload from excess body weight, accumulating evidence suggests that biomechanical stress alone cannot fully account for the disease, highlighting a potential role for adipose tissue–derived factors ^4,10^. Adipose tissue is now recognized as an active endocrine organ with profound effects on lipid and glucose metabolism as well as immune regulation ^27,50^. Notably, mice with lipodystrophy have been reported to exhibit protection against OA^28^, further implicating adipose tissue biology in OA progression, though the molecular mechanisms underlying this protection remain undefined.

Here, we identify Kindlin-2 as a critical regulator of adipocyte biology in the context of OA. Building on our previous work implicating Kindlin-2 in adipocyte hypertrophy^34^, and given the link between adipocyte hypertrophy and adipose inflammation^56,57^, we now demonstrate that adipocyte-specific deletion of Kindlin-2 limits hypertrophy, promotes TFEB-dependent autophagic flux, and consequently reduces adipose inflammation. This amelioration of adipose inflammation, rather than alterations in body weight, attenuates OA progression in mice. Importantly, animals displayed comparable body weights at the time of OA assessment (around 5 months), ruling out mechanical overload as a confounding factor. These findings underscore the importance of adipose inflammation, rather than obesity per se, in mediating OA pathogenesis.

Mechanistically, we show that Kindlin-2 directly interacts with 14-3-3 proteins to promote TFEB degradation, thereby restricting TFEB activity. Loss of Kindlin-2 disrupts this interaction, stabilizing TFEB and enhancing autophagy. Pharmacological activation of TFEB attenuated OA progression *in vitro* and *in vivo*, reinforcing the central role of the Kindlin-2/TFEB axis. TFEB, a master transcriptional regulator of lysosomal biogenesis and autophagy^35^, has previously been implicated in the control of adipocyte size, with overexpression suppressing hypertrophy and loss of TFEB exacerbating it^41,43,45,58^. Our study extends these findings by revealing that adipocyte TFEB not only regulates lipid droplet turnover via lipophagy but also exerts systemic immunomodulatory effects through modulation of adipose inflammation.

Adiposity is an important determinant of systemic inflammatory tone in metabolic disease and can modulate circulating cytokine levels^59^. However, our data indicate that adipocyte inflammatory output is not solely a passive reflection of adipose tissue mass, but is actively governed by an intrinsic signaling circuitry centered on Kindlin-2. Specifically, Kindlin-2 regulates the subcellular distribution of TFEB through its interaction with 14-3-3 proteins, thereby controlling TFEB-dependent transcriptional programs that define adipocyte inflammatory states. Notably, this regulatory event occurs at the level of intracellular signal transduction and transcriptional control, representing an upstream determinant of inflammatory gene expression rather than a downstream consequence of altered adiposity. Therefore, changes in adipose tissue mass and adipocyte-intrinsic inflammatory reprogramming should be considered mechanistically separable processes. Our findings support a model in which Kindlin-2–TFEB signaling constitutes a primary regulatory axis of adipocyte inflammatory state, which can contribute to systemic inflammatory outputs independently of adipose tissue mass per se.

These observations provide a conceptual framework that positions adipocyte autophagy as a systemic determinant of OA pathogenesis. Given that current OA research has primarily focused on cartilage-intrinsic mechanisms, our findings highlight the need to broaden this perspective to include adipose tissue–driven immune regulation. Therapeutically, targeting adipose-specific autophagy may offer dual benefits: restoring systemic immune homeostasis while protecting joint integrity. Our results suggest that clinically available metabolic modulators, such as metformin and GLP-1–based therapies, which influence lipid droplet dynamics and TFEB activity, may hold promise for OA treatment^60–62^. Rational design of lipophilic TFEB activators with adipose tissue specificity could further enhance efficacy while minimizing off-target effects^16,63^, thereby offering a refined strategy for OA and metabolic disorders.

It is noteworthy that the phenotype observed in adipocyte-specific Kindlin-2 knockout mice in the present study is largely consistent with previous reports, including our earlier study and the work by Ruiz-Ojeda et al^34,64^. Specifically, adipocyte Kindlin-2 deficiency results in adipose tissue loss and remodeling under normal chow conditions. Importantly, neither study demonstrated pronounced systemic insulin resistance in young adult mice maintained on a normal diet, whereas more severe metabolic abnormalities became evident under additional metabolic stress, such as high-fat diet feeding. Therefore, the protective effect against OA observed in our DMM model is unlikely to be secondary to systemic metabolic dysfunction. Instead, our findings support a model in which adipocyte Kindlin-2 deficiency activates TFEB-dependent transcriptional programs, leading to reduced adipose inflammation and altered adipose-derived signaling that ultimately attenuates OA progression.

Finally, our use of adipocyte-targeted mRNA editing to suppress Kindlin-2 expression underscores the translational potential of this approach. While adipose-directed AAV delivery remains less optimized than liver or muscle targeting, our findings provide proof of concept for therapeutic interventions aimed at the adipose Kindlin-2/TFEB axis.

In conclusion, our work establishes adipocyte Kindlin-2 as a critical upstream regulator of TFEB-mediated autophagy, adipose inflammation, and OA progression. These findings position the Kindlin-2–TFEB pathway as a mechanistic bridge linking metabolic dysfunction and joint disease, and highlight systemic immune modulation as a promising avenue for OA therapy.

## Materials and methods

### Animal studies

To generate *Kindlin-2^fl^/^fl^* mice, two loxP sites flanking exons 5 and 6 of the *Kindlin-2* locus were introduced via homologous recombination, as previously described^65^. Genetically engineered *TFEB^fl/fl^* mice were obtained from the Shanghai Model Organisms Center, Inc. (Shanghai, China). For conditional knockout models, transgenic mice expressing Cre recombinase under the control of the adiponectin promoters (Adipoq-Cre)^34^ were crossed with *Kindlin-2^fl/fl^* and/or *TFEB^fl/fl^* mice. The resulting genotypes including *Adipoq^Cre^; Kindlin-2^fl/fl^* (hereafter referred to as KKO), *Adipoq^Cre^; TFEB^fl/fl^* (TKO), *Adipoq^Cre^; TFEB^fl/fl^; Kindlin-2^fl/fl^* (DKO). Littermates lacking Cre expression served as controls (Ctrl). All strains were maintained on a C57BL/6 genetic background.

For pharmacological activation of TFEB, *ob/ob* (hereafter referred to as ob) or 18-month-old wild-type C57BL/6 mice were administered either the TFEB activator Curcumin analog C1 (C1)^44^ or Naringenin (N)^45^ (10 mg/kg body weight) in drinking water. Age-matched controls received vehicle (DMSO). Mice were housed in groups of five per cage under specific pathogen-free conditions, with ad libitum access to standard chow and water, at 20–24 °C with a 12-hour light/dark cycle.

All animal procedures were conducted in accordance with institutional and national ethical guidelines, and protocols were approved by the Institutional Animal Care and Use Committee (IACUC) at the Southern University of Science and Technology.

### Safranine O & fast green (S&F) staining

Safranin O/Fast Green (S&F) staining was performed to assess cartilage proteoglycan content and bone matrix composition. Briefly, tissue sections were incubated with Safranin O solution to visualize proteoglycans within the cartilage matrix, followed by rinsing with distilled water. Sections were then counterstained with Fast Green solution to label the bone matrix. After washing, slides were dehydrated through graded ethanol, cleared in xylene, and mounted with coverslips. Stained sections were examined under a light microscope^66^.

### Human samples

Human adipose tissue and articular cartilage specimens were obtained from donors at Nanjing Drum Tower Hospital (Nanjing, China). The study protocol was reviewed and approved by the Institutional Review Board of the hospital (IRB No. 2021-192-03). Written informed consent was obtained from all participants prior to sample collection.

### Cell culture and transfection

NIH3T3-L1 and SW1353 cells were cultured in Dulbecco’s Modified Eagle Medium (DMEM) supplemented with 10% fetal bovine serum (FBS) and 1% penicillin–streptomycin at 37 °C in a humidified incubator with 5% CO₂. For loss-of-function assays, cells were transfected with small interfering RNAs (siRNAs) targeting Kindlin-2 or TFEB using Lipofectamine RNAiMAX (Invitrogen, Cat. No. 13778100), according to the manufacturer’s instructions. A scrambled siRNA was used as a negative control (siNC), and sequences are listed in Table S1. For gain-of-function experiments, plasmids encoding Kindlin-2 or TFEB were transfected using Lipofectamine 3000 (Invitrogen, Cat. No. L3000015), following the manufacturer’s protocol and previously described methods^67^.

### Micro-computerized tomography (microCT) analysis

Fixed knee joints were analyzed by micro-computed tomography (microCT) using a SkyScan 1172 system (Bruker MicroCT, Kontich, Belgium), as previously described^68^. Scans were performed at 60 kV and 100 μA with an exposure time of 926 ms, yielding an isotropic voxel size of 10 μm. Image acquisition and reconstruction were performed according to the standardized guidelines and nomenclature proposed by the American Society for Bone and Mineral Research (ASBMR).

### Histological evaluation

Tissue specimens were fixed in 4% paraformaldehyde (PFA) at 4°C overnight, dehydrated through graded ethanol series, embedded in paraffin, and sectioned at a thickness of 5 μm. Paraffin sections were subsequently deparaffinized, rehydrated, and processed for hematoxylin and eosin (H&E) staining, immunohistochemistry (IHC), or immunofluorescence (IF) using established protocols^65^.

### Co-Culture System

Visceral adipose tissue (eWAT) and articular cartilage were isolated from 8-week-old C57BL/6 mice. Specifically, mice were anesthetized, and the skin and muscle layers were carefully dissected to isolate the femur from the mouse. The isolated femurs were washed three times with PBS. Using a surgical blade and forceps, the femoral head, located at the end proximal to the hip joint, was carefully separated from the bone while preserving the integrity of the cartilage as much as possible. For adipose tissue collection, the abdominal skin of the mouse was opened, and gonadal adipose tissue was isolated using forceps and scissors. The collected adipose tissue was then washed three times with PBS. For indirect co-culture, eWAT and cartilage were maintained in serum-free DMEM using 0.4-μm polyester Transwell inserts (Corning, Cat. No. 3460), with IL1β added to the eWAT compartment. Mono-cultures served as controls.

### Real-time quantitative reverse transcription PCR (RT-qPCR) analyses

Total RNA was extracted using TRIzol reagent and purified with a commercial RNA isolation kit (TransGen, ER601-01) as described previously^69^. RNA concentration and purity were assessed by A260/A280 ratios using a NanoDrop 3000 spectrophotometer. cDNA was synthesized from 1 μg of RNA using a Beyotime reverse transcription kit (D7190), following the manufacturer’s protocol. RT-qPCR was performed using SYBR Green Master Mix (Beyotime, D7260) on a real-time PCR platform^70^. Relative mRNA abundance was calculated using the ΔCt method. Primer sequences (Sangon Biotech) are listed in Table S2.

### Western blot (WB) analysis

Protein extraction and Western blotting were performed as described previously^69^. Cells were lysed in RIPA buffer (Sigma, R0278), and protein concentrations were quantified using a BCA assay kit (Cwbio, CW0014). Equal amounts of protein were resolved by SDS-PAGE and transferred onto polyvinylidene difluoride (PVDF) membranes. Membranes were blocked and incubated with primary antibodies overnight at 4 °C, followed by horseradish peroxidase (HRP)-conjugated secondary antibodies. Signals were visualized using enhanced chemiluminescence (ECL) reagents. Band intensity was quantified using ImageJ software⁷¹ and normalized to internal controls. Antibody information is provided in Table S3.

### Immunohistochemistry (IHC) and immunofluorescence (IF) staining

Paraffin-embedded tissue sections (5 μm) were deparaffinized, rehydrated, and subjected to antigen retrieval in citrate buffer (pH 6.0) at 58 °C for 16 h. For IHC, sections were incubated with primary antibodies or isotype-matched IgG controls, followed by detection with the EnVision+ System-HRP/DAB kit (Dako, K401111-2) according to the manufacturer’s protocol^71^. Slides were scanned using a Leica Aperio VERSA system. For IF, sections were incubated with primary antibodies overnight at 4 °C, followed by fluorescently labeled secondary antibodies for 1 h at room temperature. Confocal images were acquired using a Zeiss LSM980 microscope. Staining intensity was quantified with ImageJ software and normalized to controls.

### Enzyme-linked immunosorbent assay (ELISA)

Serum concentrations of IL1β, IL6, IL10, and IL1ra were measured using commercial ELISA kits according to the manufacturer’s instructions and previously established protocols^72^.

### Co-immunoprecipitation (Co-IP) assays

Co-IP assays were performed as previously described^71^. Cells were lysed in IP buffer (25 mM Tris-HCl, 150 mM NaCl, 1 mM EDTA, 1% NP-40, 5% glycerol, pH 7.4; Thermo Fisher) supplemented with a protease inhibitor cocktail. Lysates were cleared by centrifugation at 13,000 × g for 10 min at 4 °C and incubated overnight with primary antibodies, followed by Protein A/G magnetic beads for 1 h at room temperature. Immune complexes were collected using a DynaMag™-2 magnet (Thermo Fisher), washed three times with cold IP lysis buffer, and eluted in 1× SDS loading buffer at 95 °C for 5 min. Eluates were analyzed by SDS-PAGE and Western blotting.

### Structure predictions

Structural modeling of the Kindlin-2/TFEB/14-3-3 complex was performed using AlphaFold3^73^ following established protocols. Models were visualized and analyzed with PyMOL (Schrödinger, LLC) and UCSF Chimera.

### Statistical Analysis

Mice were randomly assigned to experimental groups. IF, IHC, ELISA, and histological assessments were performed in a blinded manner. Statistical analyses were conducted using GraphPad Prism 8. Comparisons between two groups were made using two-tailed unpaired Student’s *t*-tests, while one-way ANOVA followed by Tukey’s post-hoc test was applied for multiple comparisons. Results are expressed as mean ± standard deviation (SD). A p < 0.05 was considered statistically significant.

## Acknowledgments

The authors acknowledge the assistance of Core Research Facilities of Southern University of Science and Technology (SUSTech). This work was supported, in part, by the National Key R&D Program of China (2024YFA0919200), the National Natural Science Foundation of China Grants (82372476, 82350710800, and 824B2074), Guangdong Provincial Science and Technology Innovation Council Grant (2017B030301018).

## Author contributions

Study design: Guixing Ma and Huiling Cao. Study conducts, data collection and analysis: Guixing Ma, Wei Pang, Fen Wang, Zhen Ding, Yong Chen, Rui Du, Litong Chen and Huiling Cao. Data interpretation: Huiling Cao, Guixing Ma, Wei Pang, Zhen Ding. Drafting the manuscript: Huiling Cao and Guixing Ma. Huiling Cao take the responsibility for the integrity of the data analysis.

## Data and materials availability

All data related to the present study are available within the Article or the Supplementary Materials. All data are available from the corresponding authors upon reasonable request.

## Supplementary Tables

**Table S1.**
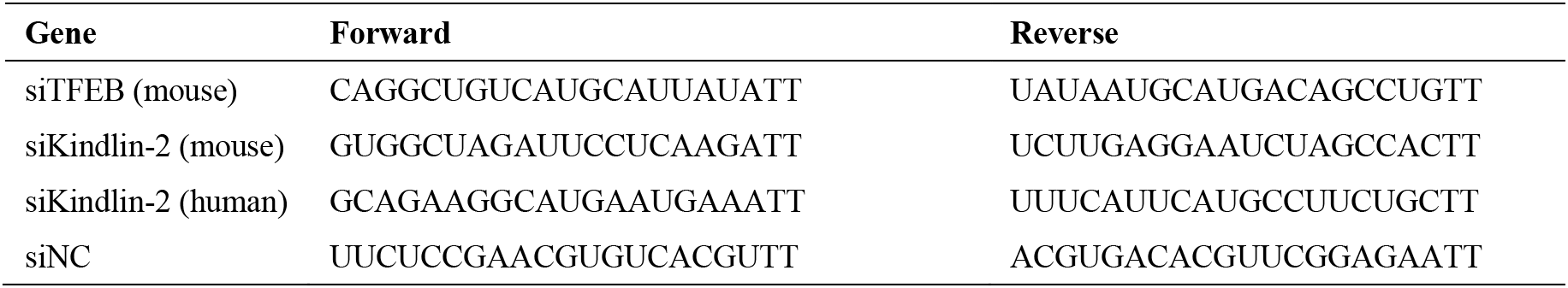
Sequences of DNA and RNA used in this study.

**Table S2.**
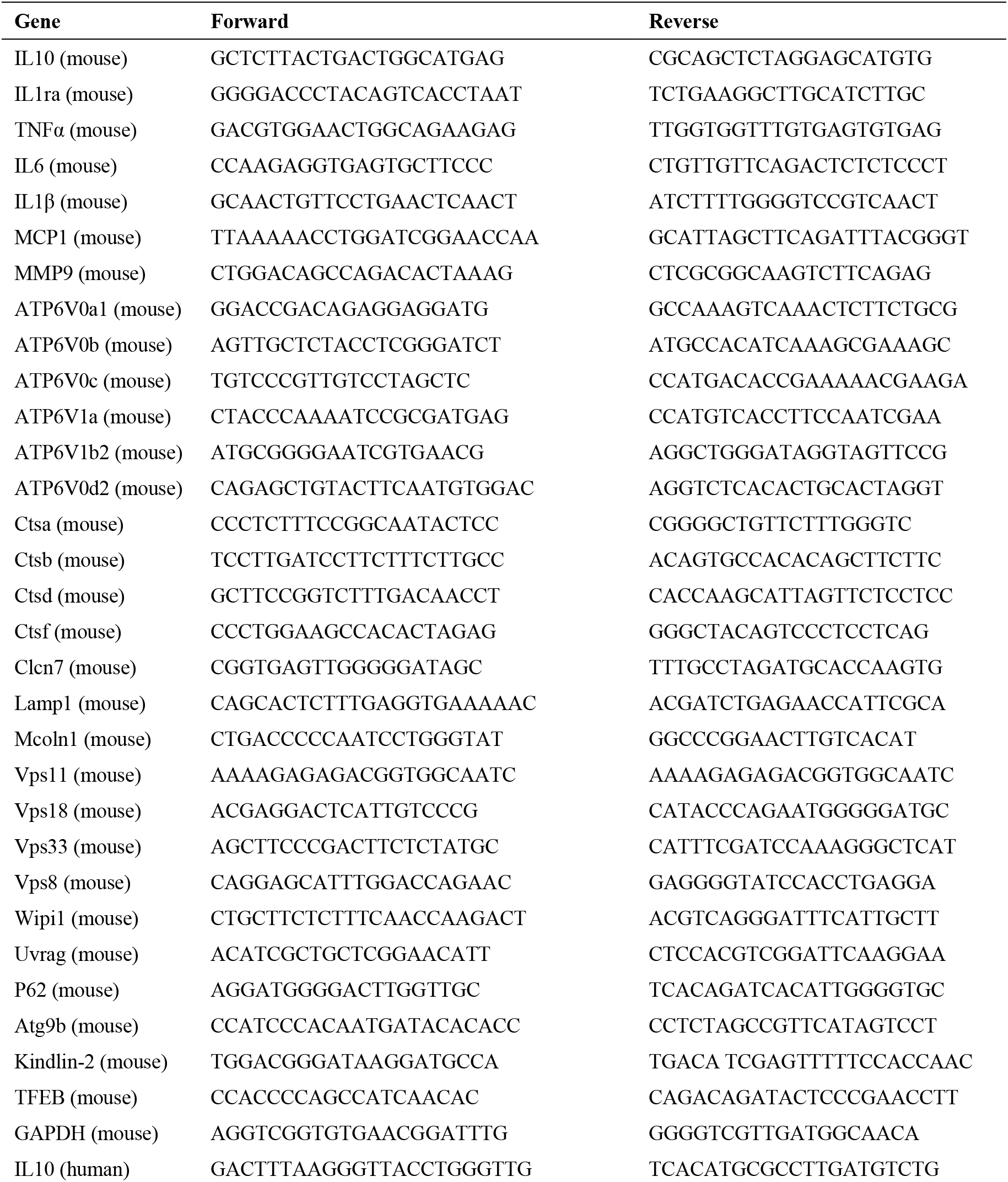
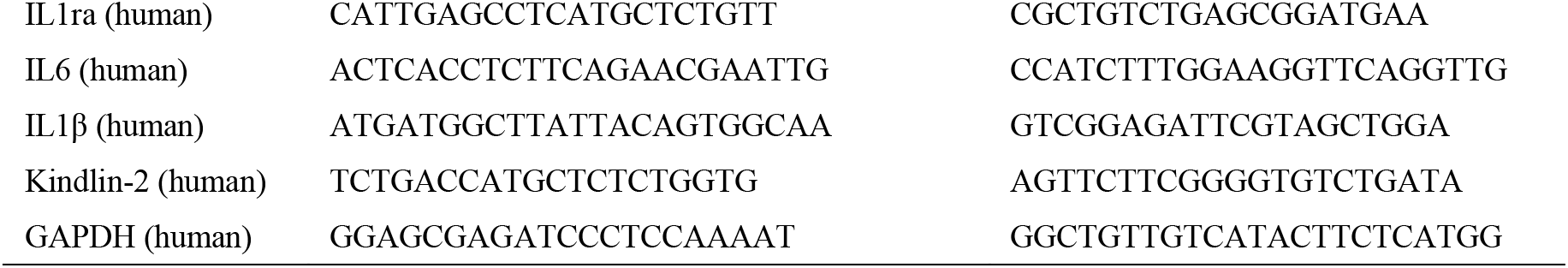
Primers used in this study.

**Table S3.** Antibodies, chemicals, peptides, recombinant proteins, and kits used in this study.

| **Antibodies** |  |  |
|---|---|---|
| Runx2 | Huabio | Cat#ET1612-47 |
| Acan | ABClonal | Cat#A8536 |
| MMP13 | ABClonal | Cat#A11148 |
| Sox9 | ABClonal | Cat#A19710 |
| IL1ra | ABClonal | Cat#A11103 |
| IL10 | ABClonal | Cat#A12255 |
| IL1β | ABClonal | Cat#A19635 |
| TNFα | ABClonal | Cat#A11534 |
| IL6 | Servicebio | Cat#GB11117-50 |
| Kindlin-2 | Merck Millipore | MAB2617 |
| TFEB | ABClonal | Cat#A7311 |
| 14-3-3 | ABClonal | Cat#A23829 |
| P62 | ABClonal | Cat#A19700 |
| LC3B | Selleck | Cat#F0145 |
| Actin | Servicebio | Cat#GB15003-100 |
| GAPDH | Servicebio | Cat#GB11002-100 |
| Col10a1 | Huabio | Cat#ET1702-13 |
| **Chemicals, peptides, and recombinant proteins** |  |  |
| rhRANKL | R&D Systems | Cat#462-TEC-010/CF |
| rhM-GSF | R&D Systems | Cat#416-ML-010/CF |
| Lipofectamine RNAiMAX | Invitrogen | Cat#13778150 |
| PEI | Servicebio | Cat# G1805 |
| SYBR | Beyotime | Cat#D7260 |
| **Critical commercial assays** |  |  |
| IL6 ELISA kit | Servicebio | Cat# GEM0001 |
| IL10 ELISA kit | Servicebio | Cat# GEM0003 |
| IL1β ELISA kit | Servicebio | Cat# GEM0002 |
| IL1ra ELISA kit | ABClonal | Cat#RK04182 |
| Total RNA isolating kit | Transgen | Cat#ER601-01 |
| First-standard cDNA synthesis kit | GeneCopeia | Cat#QP114 |
| miRNA RT-qPCR detection kit | GeneCopeia | Cat#QP011 |
| EnVision+System-HRP (DAB) kit | Dako | Cat#K401111-2 |

## Supplementary Figures

**Figure S1.**
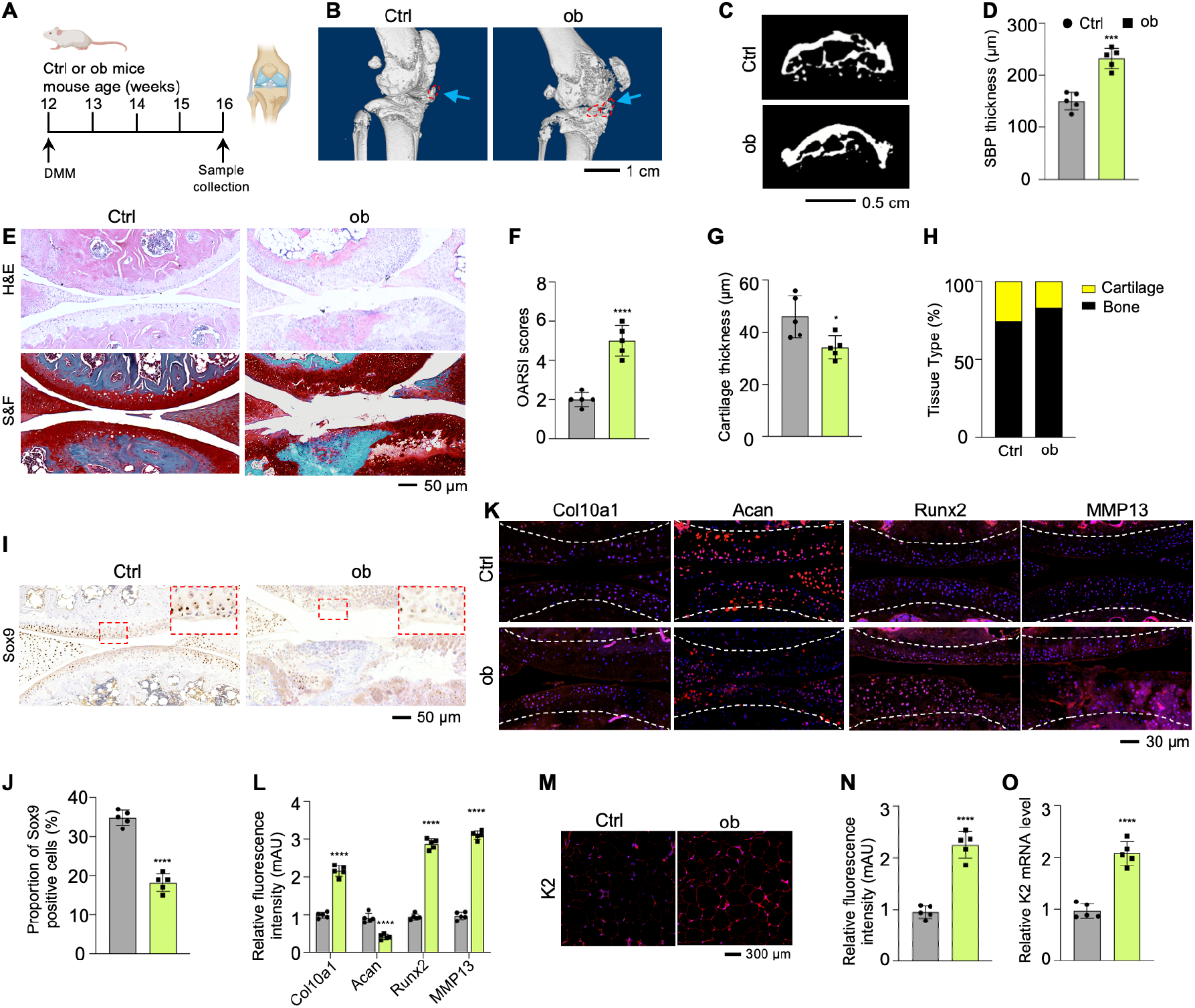
Obesity accelerates osteoarthritis (OA) progression in mice. **(A)** Schematic of the experimental design: diet-induced obese (ob) or lean control (Ctrl) mice underwent destabilization of the medial meniscus (DMM) surgery at 3 months of age; tissues were collected 4 weeks post-surgery. **(B)** Representative 3D reconstructed microCT images of knee joints showing osteophyte formation (arrowheads). Scale bar, 1 cm. **(C, D)** Representative 2D coronal microCT images **(C)** and quantification of subchondral bone trabecular thickness **(D)** at 4 weeks post-DMM. Scale bar, 0.5 cm. **(E)** Representative hematoxylin and eosin (H&E) and safranin O/fast green (S&F)-stained sections of knee joints 4 weeks post-DMM. Scale bar, 50 μm. **(F-H)** Quantification of OARSI score **(F)**, average articular cartilage thickness **(G)**, and cartilage-to-bone area ratio **(H)** from S&F-stained sections. **(I, J)** Representative immunohistochemistry (IHC) staining for Sox9 in articular cartilage **(I)** and its quantification **(J)**. Scale bar, 50 μm. **(K, L)** Representative immunofluorescence (IF) staining **(K)** and quantification **(L)** for Col10a1, Acan, Runx2, and MMP13 in articular cartilage. Scale bar, 30 μm. **(M, N)** Representative IF staining **(M)** and quantification **(N)** of Kindlin-2 in epididymal white adipose tissue (eWAT). Scale bar, 300 μm. **(O)** Relative mRNA expression of Kindlin-2 in eWAT assessed by RT-qPCR. N = 5 mice per group. *P < 0.05, **P < 0.01, ***P < 0.001, ****P < 0.0001, versus controls. Data were analyzed by student’s *t* test, followed by Tukey’s post hoc test. Data are expressed as the mean ± standard deviation (sd).

**Figure S2.**
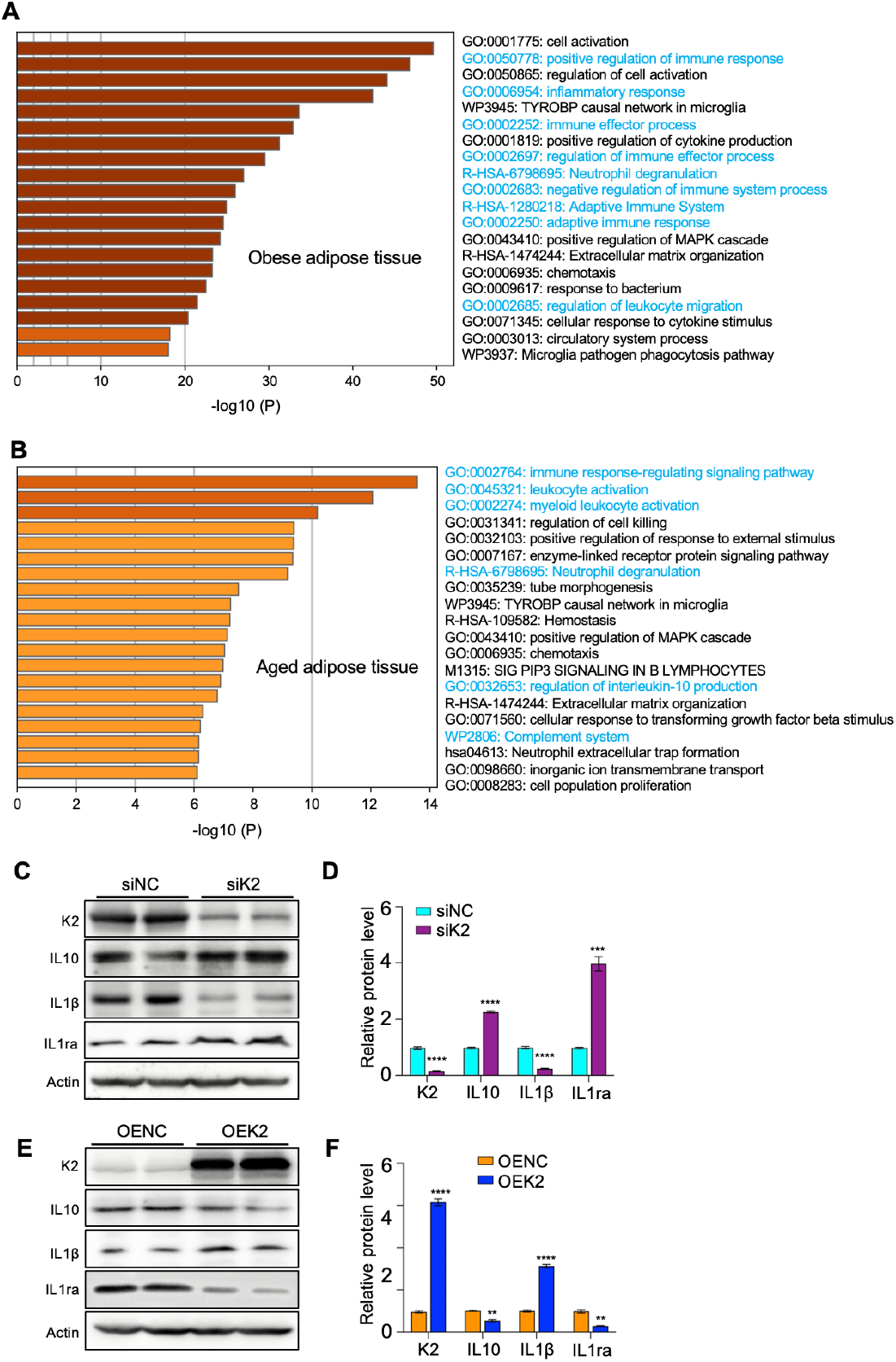
Transcriptomic profiling identifies altered adipose inflammation in obesity and aging. **(A)** Gene set enrichment analysis (GSEA) showing significantly perturbed inflammatory pathways in adipose tissue from diet-induced obese mice (vs. lean controls). **(B)** GSEA pathway plots showing significantly perturbed inflammatory pathways in adipose tissue from aged mice (vs. young controls). **(C, D)** Western blot analysis (**C**) and quantification (**D**) of inflammatory factors in 3T3-L1 preadipocytes after Kindlin-2 knockdown (siK2). n = 3 biologically independent experiments. **(E, F)** Western blot analysis (**E**) and quantification (**F**) of inflammatory-associated factors in 3T3-L1 cells following Kindlin-2 overexpression (OEK2). n = 3 biologically independent experiments. Data were analyzed by student’s *t* test, followed by Tukey’s post hoc test. Data are expressed as the mean ± standard deviation (sd).

**Figure S3.**
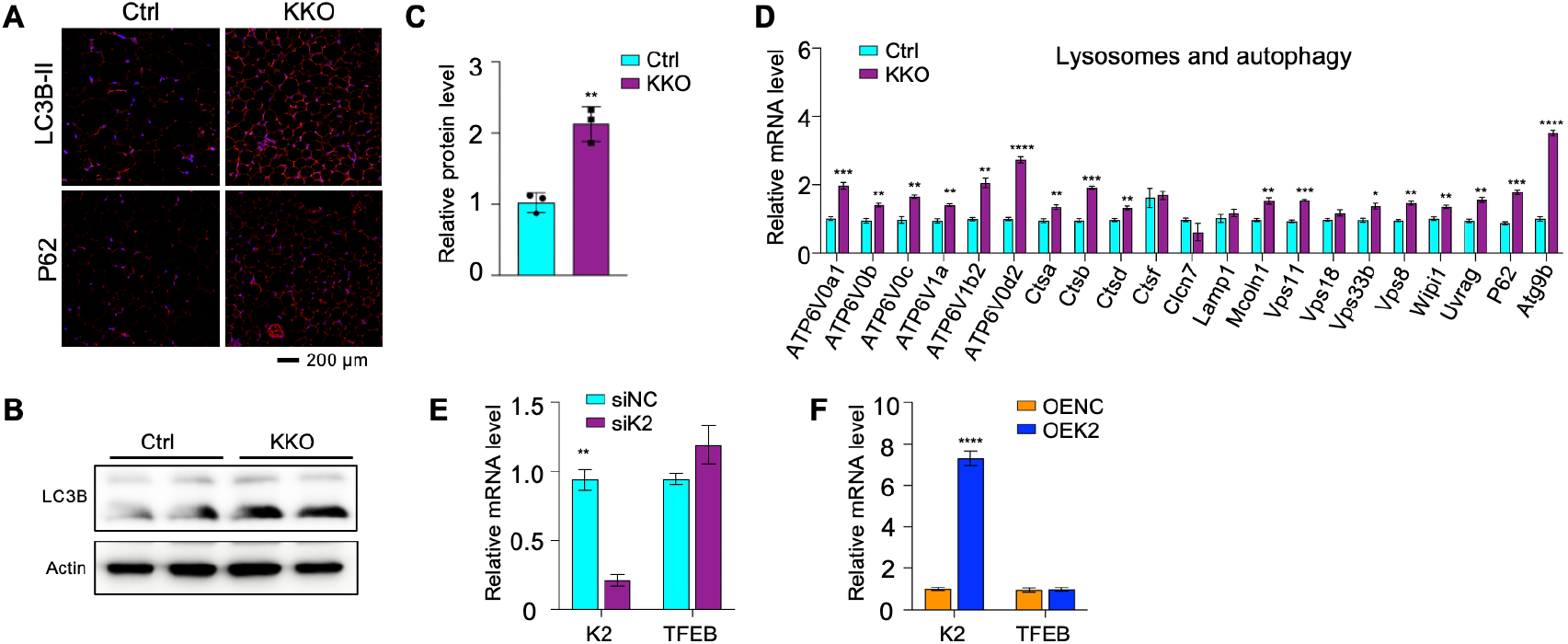
Adipose-specific Kindlin-2 deletion enhances autophagic flux. **(A-C)** Representative IF staining and WB for P62 and LC3B-II in eWAT from control and adipocyte-specific Kindlin-2 knockout (KKO) mice. Scale bar, 200 μm. **(D)** mRNA expression of lysosomal and autophagy-related genes in eWAT from the indicated groups, assessed by RT-qPCR. **(E)** mRNA levels of Kindlin-2 and TFEB in 3T3-L1 preadipocytes transfected with control siRNA (siNC) or Kindlin-2-specific siRNA (siK2), assessed by RT-qPCR. **(F)** mRNA levels of Kindlin-2 and TFEB in 3T3-L1 preadipocytes transduced with control (OENC) or Kindlin-2 overexpression (OEK2) vector, assessed by RT-qPCR. n = 3 biologically independent experiments. *P < 0.05, **P < 0.01, ***P < 0.001, ****P < 0.0001, versus controls. Data were analyzed by student’s *t* test, followed by Tukey’s post hoc test. Data are expressed as the mean ± standard deviation (sd).

**Figure S4.**
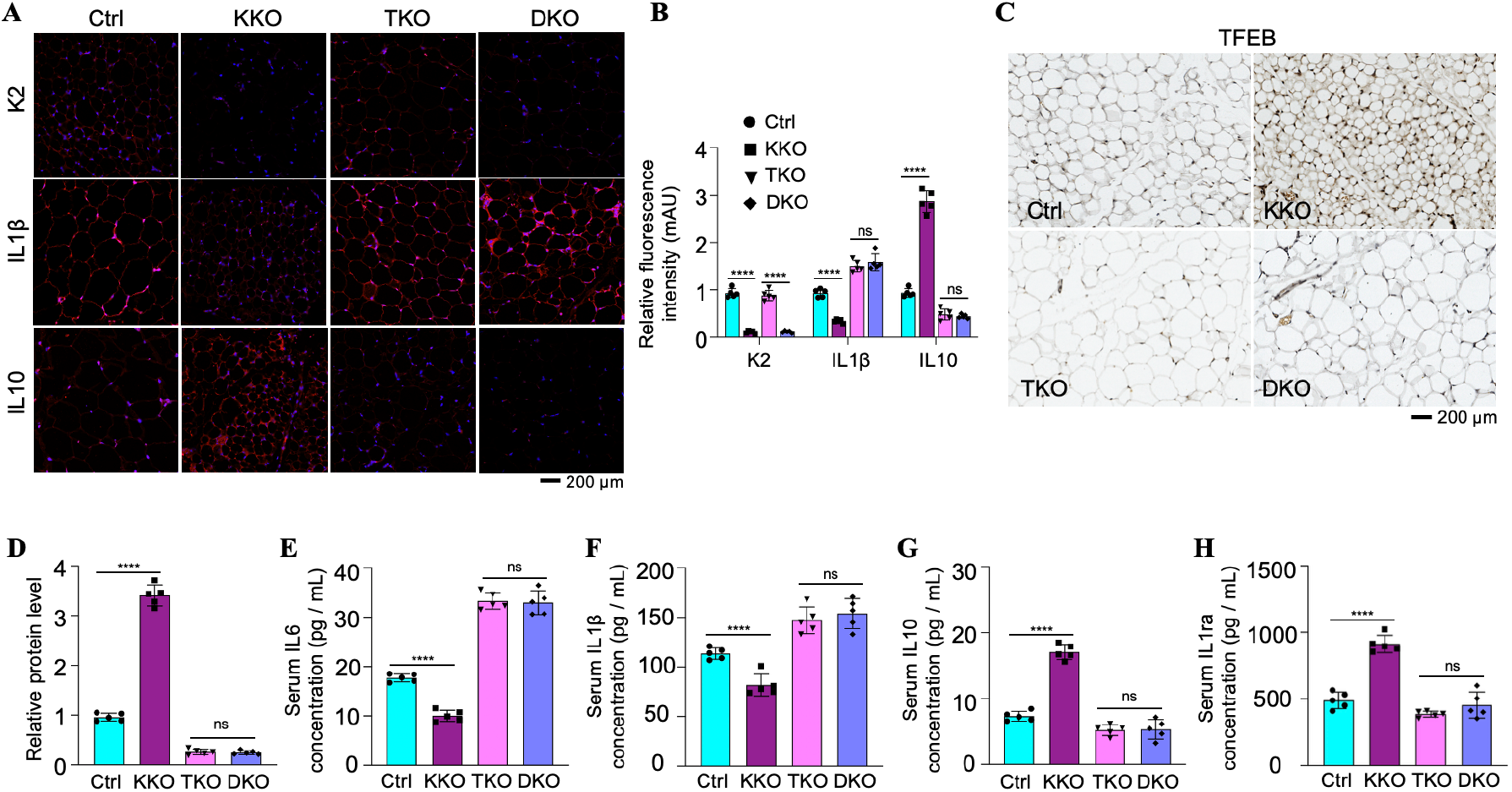
Loss of TFEB in adipocytes counteracts Kindlin-2 deficiency-induced inflammation reprogramming. **(A, B)** Representative IF staining **(A)** and quantification **(B)** of eWAT from littermate control (Ctrl), Kindlin-2 adipocyte-specific knockout (KKO), TFEB adipocyte-specific knockout (TKO), and Kindlin-2/TFEB double adipocyte-specific knockout (DKO) mice. Scale bar, 200 μm. **(C, D)** Representative IHC staining for TFEB **(C)** and corresponding quantification **(D)** in eWAT from the indicated genotypes. Scale bar, 200 μm. **(E-H)** Serum levels of pro- and anti-inflammatory cytokines measured by ELISA. n = 5 mice per group. Data are presented as mean ± standard deviation (SD). *P < 0.05, **P < 0.01, ***P < 0.001, ****P < 0.0001, versus controls. Data were analyzed by one way ANOVA, followed by Tukey’s post hoc test. Data are expressed as the mean ± standard deviation (sd).

**Figure S5.**
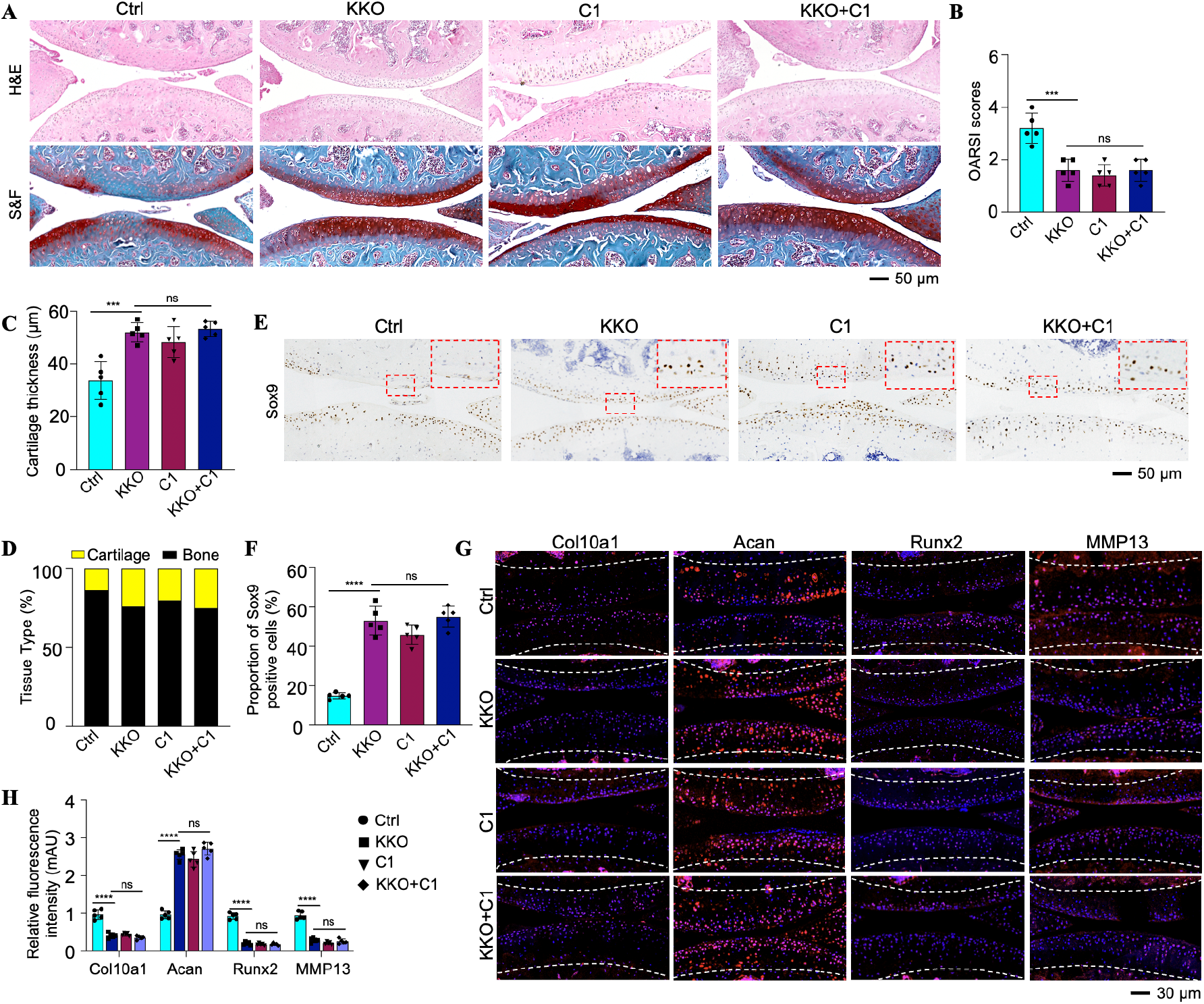
Systemic TFEB activation does not further enhance osteoarthritis protection in adipocyte-specific Kindlin-2 knockout mice. **(A-D)** Histopathological analysis of knee joints in mice following treatment. Representative H&E and S&F-stained sections **(A)**, quantification of OARSI score **(B)**, average articular cartilage thickness **(C)**, and cartilage-to-bone area ratio **(D)** in control mice (Ctrl) or KKO mice treated with vehicle or the TFEB activator curcumin analog C1 (C1, KKO + C1). Scale bar, 50 μm. **(E, F)** Representative IHC staining **(E)** and quantification **(F)** for SOX9 in articular cartilage. Scale bar, 50 μm. **(G, H)** Representative IF staining **(G)** and quantification **(H)** for Col10a1, Acan, Runx2, and MMP13 in articular cartilage. Scale bar, 30 μm. n = 5 male mice per group. Data are presented as mean ± standard deviation (SD). *P < 0.05, **P < 0.01, ***P < 0.001, ****P < 0.0001, versus controls. Data were analyzed by one way ANOVA, followed by Tukey’s post hoc test. Data are expressed as the mean ± standard deviation (sd).

**Figure S6.**
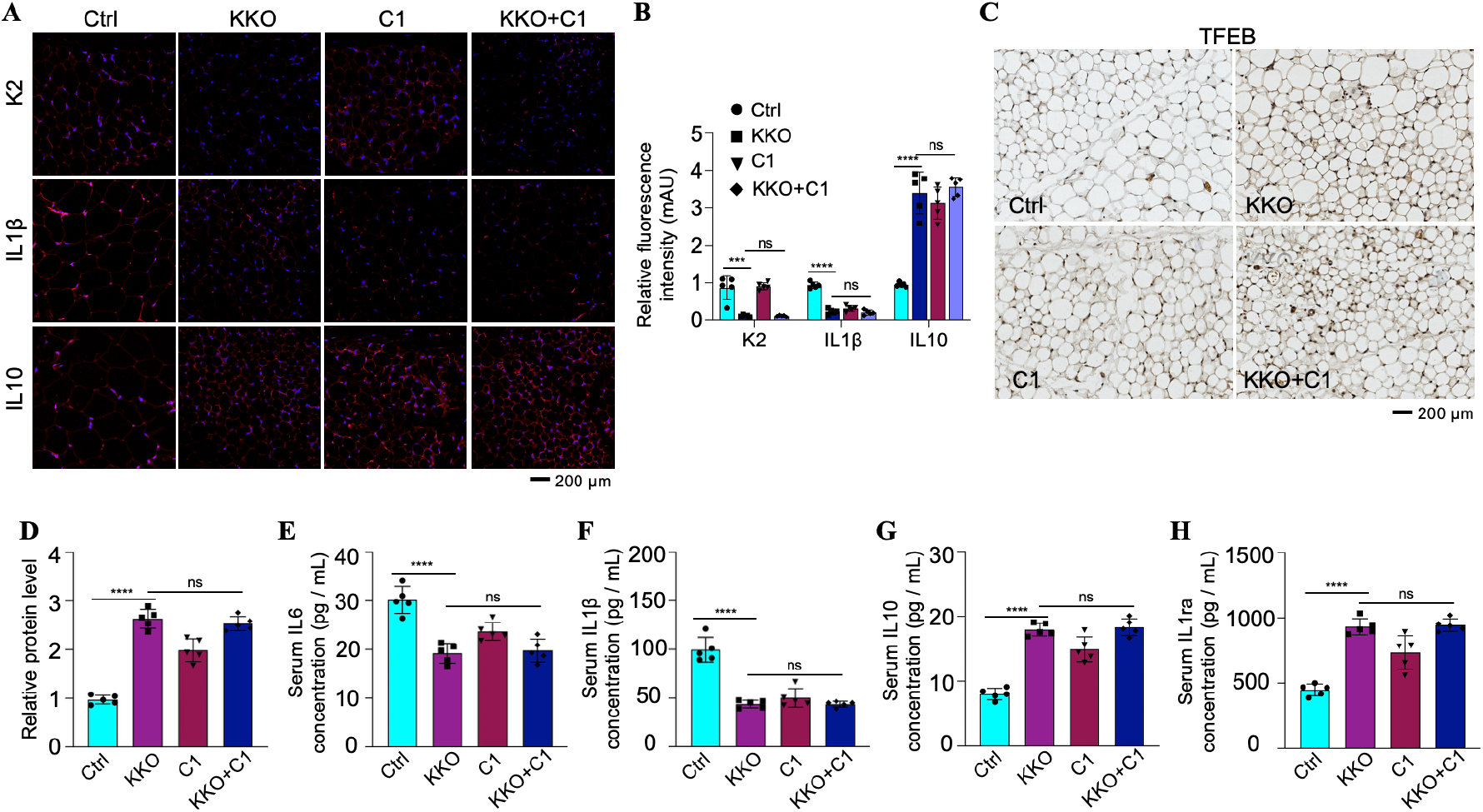
Systemic TFEB activation does not further enhance adipose inflammation reprogramming in adipocyte-specific Kindlin-2 knockout mice. **(A, B)** Representative IF staining **(A)** and quantification **(B)** of eWAT from control mice treated with vehicle (Ctrl) or the TFEB activator curcumin analog C1 (C1), and from KKO mice treated with vehicle or C1 (KKO + C1). Scale bar, 200 μm. **(C, D)** Representative IHC staining **(C)** for TFEB and quantification **(D)** in eWAT from the indicated groups. Scale bar, 200 μm. **(E-H)** Serum levels of pro- and anti-inflammatory cytokines measured by ELISA. n = 5 mice per group. Data are presented as mean ± standard deviation (SD). *P < 0.05, **P < 0.01, ***P < 0.001, ****P < 0.0001, versus controls. Data were analyzed by one way ANOVA, followed by Tukey’s post hoc test. Data are expressed as the mean ± standard deviation (sd).

**Figure S7.**
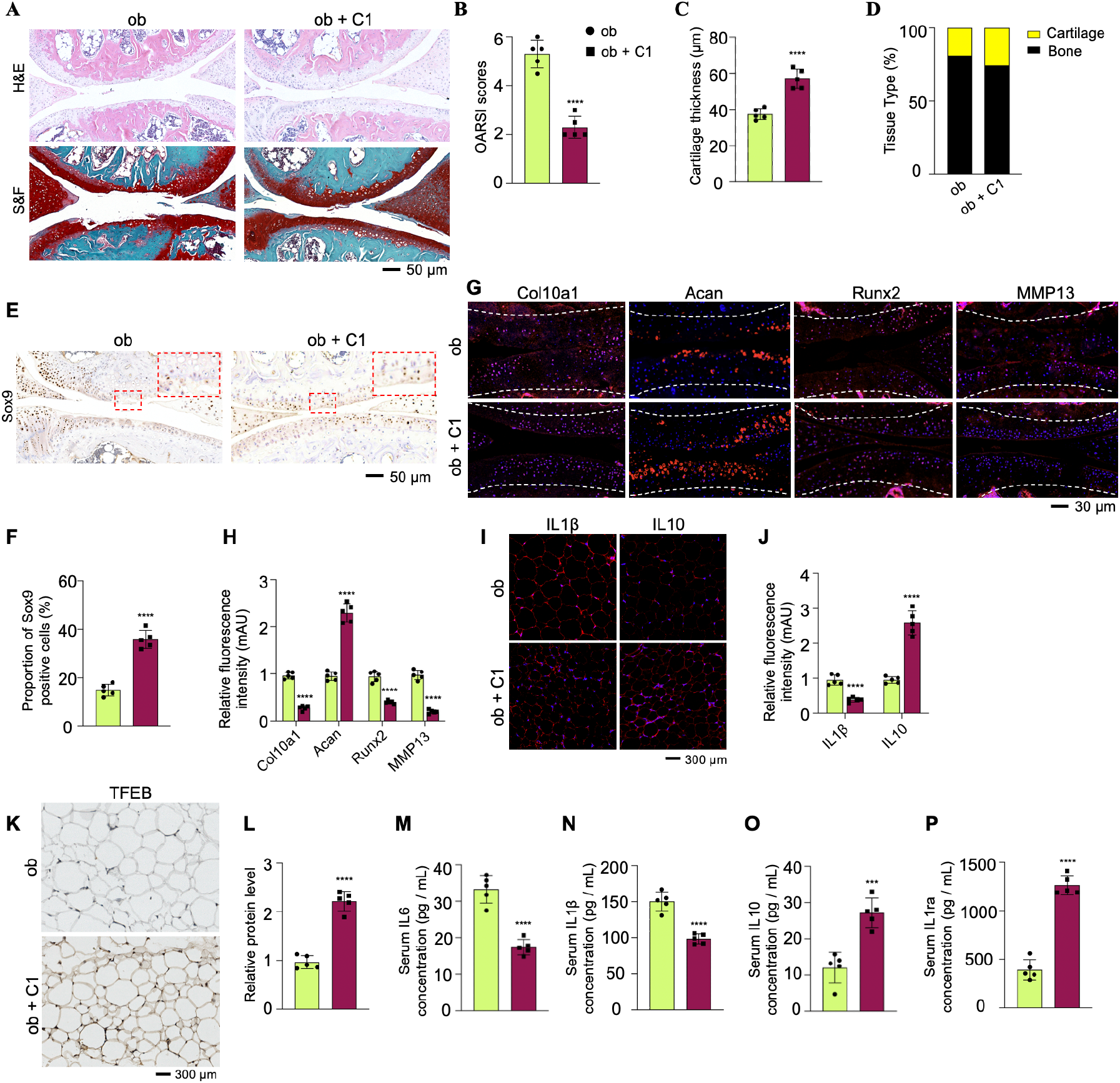
Therapeutic activation of TFEB in adipose tissue ameliorates obesity-associated osteoarthritis. **(A-D)** Representative H&E and S&F-stained knee joint sections **(A)**, quantification of OARSI scores **(B)**, average articular cartilage thickness **(C)**, and cartilage-to-bone area ratio **(D)** in diet-induced obese (ob) mice treated with TFEB activator curcumin analog C1 (ob+C1). Scale bar, 50 μm. **(E, F)** Representative IHC staining **(E)** and quantification **(F)** for SOX9 in articular cartilage. Scale bar, 50 μm. **(G, H)** Representative IF staining **(G)** and quantification **(H)** for Col10a1, Acan, Runx2, and MMP13 in articular cartilage. Scale bar, 30 μm. **(I, J)** Representative IF staining **(I)** and quantification **(J)** in eWAT. Scale bar, 200 μm. **(K, L)** Representative IHC staining **(K)** for TFEB and quantification **(L)** in eWAT from the indicated groups. Scale bar, 200 μm. **(M-P)** Serum levels of pro- and anti-inflammatory cytokines measured by ELISA. n = 5 mice per group. *P < 0.05, **P < 0.01, ***P < 0.001, ****P < 0.0001, versus controls. Data were analyzed by student’s *t* test, followed by Tukey’s post hoc test. Data are expressed as the mean ± standard deviation (sd).

**Figure S8.**
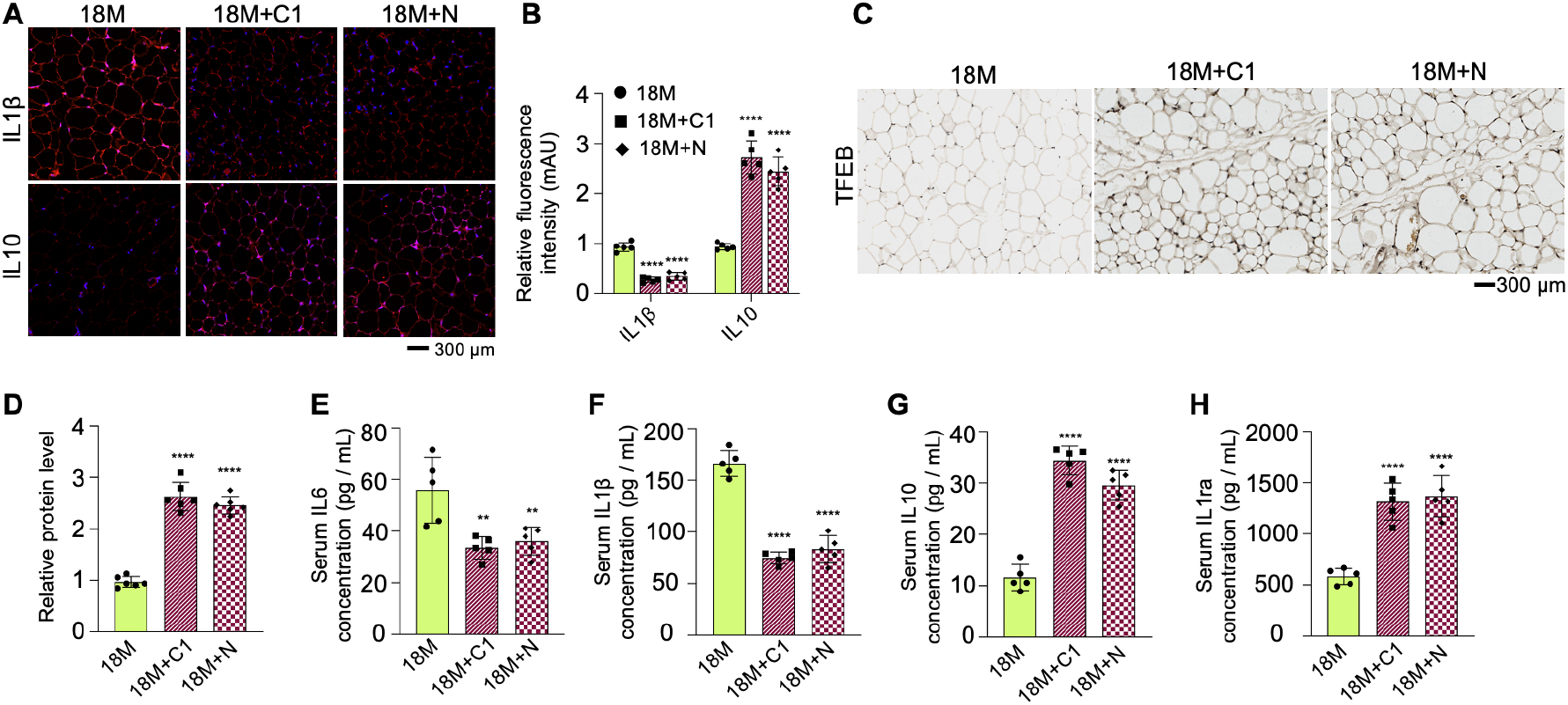
Therapeutic activation of TFEB reprograms adipose inflammation in aged mice. **(A, B)** Representative IF staining **(A)** and quantification **(B)** in eWAT from 18-month-old mice treated with vehicle (18M), the TFEB activator curcumin analog C1 (18M+C1), or naringenin (18M+N). Scale bar, 200 μm. **(C, D)** Representative IHC staining **(C)** for TFEB and quantification **(D)** in eWAT from the indicated groups. Scale bar, 200 μm. **(E-H)** Serum levels of pro- and anti-inflammatory cytokines measured by ELISA. n = 5 mice per group. Data are presented as mean ± standard deviation (SD). *P < 0.05, **P < 0.01, ***P < 0.001, ****P < 0.0001, versus controls. Data were analyzed by one way ANOVA, followed by Tukey’s post hoc test. Data are expressed as the mean ± standard deviation (sd).

**Figure S9.**
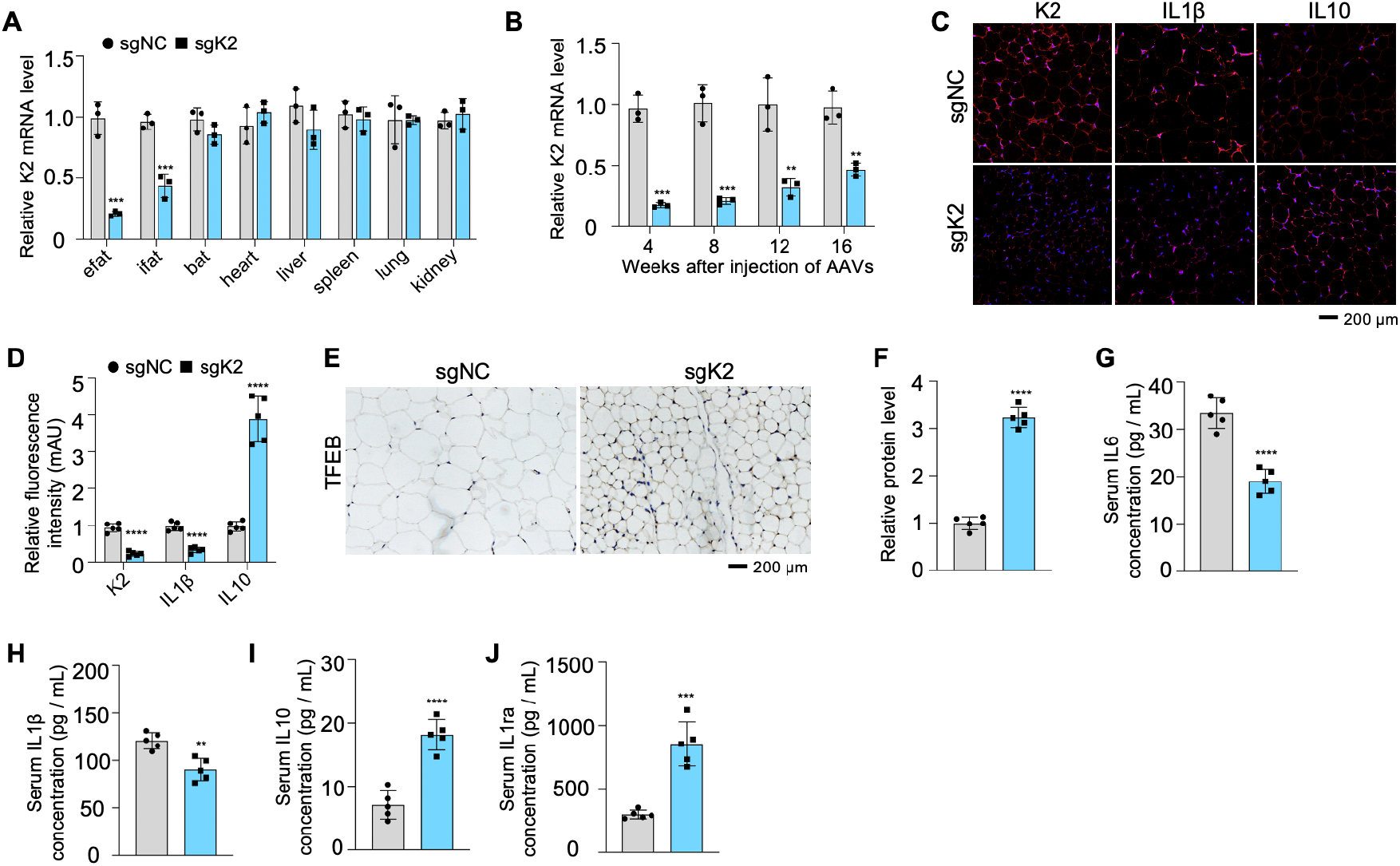
Adipose-specific CasRx-mediated mRNA editing of Kindlin-2 reprograms adipose inflammation. **(A, B)** mRNA expression of Kindlin-2 in organs 4 weeks after injection of AAVs **(A)** and eWAT from the indicated groups of different time after injection **(B)**, assessed by RT-qPCR. **(C, D)** Representative IF staining **(C)** and quantification **(D)** in eWAT from mice treated with control guide RNA (sgNC) or Kindlin-2 specific guide RNA (sgK2). Scale bar, 200 μm. **(E, F)** Representative IHC staining **(E)** for TFEB and quantification **(F)** in eWAT from the indicated groups. Scale bar, 200 μm. **(G-J)** Serum levels of pro- and anti-inflammatory cytokines measured by ELISA. n = 5 mice per group. Data are presented as mean ± standard deviation (SD). *P < 0.05, **P < 0.01, ***P < 0.001, ****P < 0.0001, versus controls. Data were analyzed by student’s *t* test, followed by Tukey’s post hoc test. Data are expressed as the mean ± standard deviation (sd).

